# The C-terminal region of Dbp9 promotes nucleolar localization and pre-60S particle engagement

**DOI:** 10.64898/2026.12.23.776162

**Authors:** Ferdinand Weidner, Caroline de Almeida, Giulia Basile, Daan Overwijn, Nicole Beuret, Maria Hondele

**Affiliations:** Biozentrum, University of Basel, Spitalstrasse 41, 4056 Basel, Switzerland

**Keywords:** Dbp9, Rpl3, Nucleolus, Intrinsically disordered regions (IDRs), DEAD-box ATPases (DDXs), 60S ribosomal subunit maturation

## Abstract

Ribosome biogenesis depends on numerous closely related DEAD-box ATPases (DDXs) to perform distinct remodeling functions. How their intrinsically disordered regions (IDRs) contribute to functional specificity remains poorly understood. Here, we identify two segments within the C-terminal IDR of yeast Dbp9, both essential for 60S subunit assembly. A positively charged segment enhances RNA binding, promotes RNA-dependent condensation and directs nucleolar localization. We find that charged IDRs and condensate formation are common among yeast nucleolar DDXs, suggesting a broader role for multivalent RNA interactions in nucleolar retention. The adjacent sequence-conserved segment of Dbp9 contributes to a predicted binding pocket for ribosomal protein Rpl3. Mutations in this pocket reduce Dbp9 association with Rpl3 and early pre-60S assembly factors and impair pre-rRNA processing and 60S subunit production. The C-terminal IDR of DDX56, the human ortholog of Dbp9, shares this functional modularity. Our findings implicate a previously uncharacterized Dbp9–Rpl3 interaction in early 60S maturation and reveal how a single IDR can direct an enzyme to both its cellular compartment and its molecular site of action.

## Introduction

Ribosome biogenesis is a complex, highly coordinated process in which nascent ribosomal RNA (rRNA) undergoes progressive folding and association with ribosomal proteins, assisted by numerous assembly factors. This process requires extensive remodeling of RNA structure and ribonucleoprotein particles to resolve non-productive conformations and enable successive maturation steps (Klinge & Woolford, 2019; Dörner et al, 2023; Broeck & Klinge, 2024). In eukaryotes, most stages of ribosome biogenesis are organized within the nucleolus, a biomolecular condensate that spatially coordinates rRNA transcription, processing and ribosomal subunit assembly (Lafontaine et al, 2021; Shan et al, 2026).

DEAD-box ATPases (DDXs) are key RNA-remodeling enzymes, with more than half of the eukaryotic DEAD-box proteins involved in ribosome biogenesis (Bohnsack et al, 2023; Broeck & Klinge, 2024; Dörner & Hondele, 2024). Individual DDX proteins act at distinct stages of ribosomal subunit maturation, facilitating pre-rRNA structural rearrangements, the release of small nucleolar RNAs (snoRNAs), and the association or dissociation of ribosomal proteins and assembly factors (Bohnsack et al, 2023; Broeck & Klinge, 2024; Dörner & Hondele, 2024). Despite these diverse functions, DDX proteins share a highly conserved catalytic core composed of two RecA-like domains with generally limited RNA sequence specificity (Sengoku et al, 2006; Linder & Jankowsky, 2011; Ozgur et al, 2015). A central question is therefore how DDX proteins achieve the functional specificity required to perform distinct roles within the same cellular compartment.

Functional specificity of DDX proteins can arise from variable regions outside their conserved catalytic core (Rudolph & Klostermeier, 2015; Weis & Hondele, 2022; Bohnsack et al, 2023). These regions differ substantially in length and sequence between family members and frequently contain extensive intrinsically disordered regions (IDRs) (Weis & Hondele, 2022). Through interactions with RNA and proteins, IDRs can influence substrate association and subcellular localization (Rudolph & Klostermeier, 2015; Dominique et al, 2024; Holehouse & Kragelund, 2024). Many of them have also been demonstrated to contribute to multivalent interactions that drive formation of biomolecular condensates (Overwijn & Hondele, 2023). The ability of IDRs to mediate diverse molecular interactions may be particularly important for nucleolar DDX proteins and contribute to functional specificity at two levels: enrichment within the RNA-rich nucleolus and association with specific pre-ribosomal intermediates (Lafontaine et al, 2021; Bohnsack et al, 2023; Dominique et al, 2024; Dörner & Hondele, 2024; Dogra et al, 2026).

Although the functions of several DDX proteins in ribosome biogenesis have been characterized in considerable detail, others remain poorly understood, and the contributions of their IDRs are often unclear even for well-characterized family members. One example is Dbp9, an essential nucleolar DEAD-box ATPase required for maturation of the large (60S) ribosomal subunit (Daugeron et al, 2001). Genetic interactions link Dbp9 to an early pre-60S assembly network involving the DEAD-box proteins Dbp6 and Dbp7 and the ribosomal protein Rpl3 (uL3) (Rosado et al, 2006; Daugeron et al, 2001). Within this network, Dbp7 facilitates remodeling of domains V and VI of the 25S rRNA and efficient incorporation of Rpl3, which stabilizes long-range rRNA interactions during early pre-60S maturation (Aquino et al, 2021). However, the molecular interactions underlying the function of Dbp9 within this network, including the contributions of its IDRs, have not been defined.

Here, we identify two essential segments within the C-terminal IDR of Dbp9, both required for efficient pre-rRNA processing and 60S subunit production. A positively charged segment enhances RNA binding, promotes condensation with RNA in vitro and directs nucleolar localization; similar charge patterns and RNA-dependent condensation are common among yeast nucleolar DDXs. An adjacent sequence-conserved segment contributes to a predicted Rpl3-binding pocket, and mutations targeting this interface reduce Rpl3 association and impair 60S ribosome biogenesis. The modular organization and the distinct roles of the two segments are conserved in the human ortholog DDX56. Together, our findings reveal how distinct segments within a single IDR encode complementary levels of specificity during ribosome biogenesis: nucleolar targeting and selective association with pre-ribosomal intermediates.

## Results

### Three intrinsically disordered regions contribute differently to Dbp9 function

Dbp9 is an essential nucleolar DDX involved in early 60S ribosomal subunit assembly, yet its precise molecular function during ribosome biogenesis remains incompletely understood. In addition to its conserved catalytic core, Dbp9 contains three poorly characterized intrinsically disordered regions (IDRs). Combining AlphaFold structural predictions with sequence-based predictions of condensation propensity using FuzDrop, we identified an N-terminal region (N), an internal loop extending from the conserved RecA2 domain (int), and a C-terminal extension (C) (Fig 1A and 1B).

**Figure 1.**
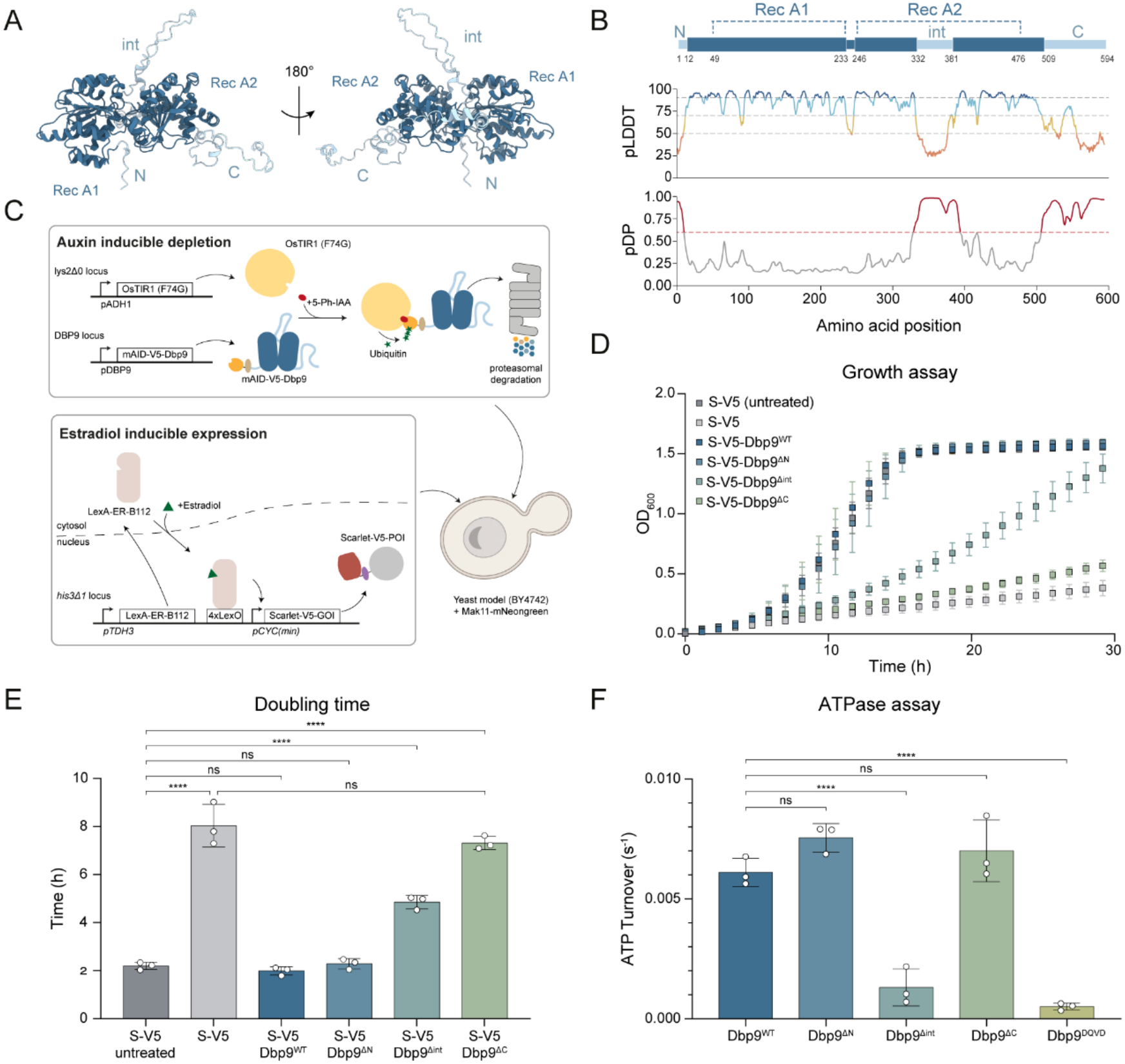
Distinct IDRs of Dbp9 differentially contribute to growth and ATPase activity. (A) AlphaFold-predicted structural model of Dbp9 (UniProt: Q06218), with the RecA1 and RecA2 domains of the catalytic core shown in dark blue and the three predicted IDRs in light blue (B) Schematic representation of Dbp9, with the conserved catalytic core shown in dark blue and the three predicted IDRs in light blue. The upper profile shows AlphaFold-predicted local distance difference test (pLDDT) scores, with confidence levels indicated by color: dark blue, very high (≥90); light blue, high (70–89); yellow, low (50–69); and orange, very low (<50). The lower profile shows the predicted droplet-promoting probability (pDP) calculated using FuzDrop. The horizontal line indicates the threshold of 0.60, the color red highlights the droplet-promoting regions. (C) Schematic of the engineered yeast strain combining auxin-inducible degradation of endogenous Dbp9 with estradiol-inducible expression of Scarlet-V5-tagged rescue constructs. The respective integration loci and promoters are indicated in the scheme. Addition of 5-Ph-IAA triggers degradation of endogenous mAID-V5-Dbp9, while estradiol induces expression of the rescue constructs. Endogenously tagged Mak11-mNeonGreen serves as a nucleolar marker. (D) Growth curves at 30 °C of yeast strains expressing the indicated Scarlet-V5 constructs following depletion of endogenous Dbp9 (n = 3). A strain expressing Scarlet-V5 alone was included under induced (S-V5) and untreated (S-V5 untreated) conditions. Expression of the rescue constructs is shown in Fig EV1A. Growth curves of strains under untreated conditions are shown in Fig EV1B-C. (E) Doubling times calculated from the growth curves in D (n = 3). Statistical significance was determined by one-way ANOVA followed by Tukey’s multiple comparisons test (*, P < 0.0332; ****, P < 0.0001; ns, not significant). Bars represent mean ± SD, with individual replicates shown as dots. (F) In vitro ATPase activity of the indicated construct. ATP turnover rates are expressed in s⁻¹. Statistical significance was determined by one-way ANOVA followed by Dunnett’s multiple-comparisons test, comparing each variant with Dbp9^WT^ (****, p < 0.0001; ns, not significant). Bars represent mean ± SD, with individual replicates shown as dots. A representative Coomassie-stained SDS–PAGE gel of purified proteins used in the ATPase assay is shown in Fig EV1E.

We first assessed whether these IDRs have functional importance in vivo. Since Dbp9 is an essential protein in yeast, we established a system that combines auxin-inducible degradation of endogenous Dbp9 together with estradiol-inducible expression of exogenous Dbp9 variants (Fig 1C and EV1A). Endogenous Dbp9 was N-terminally tagged with the mAID degron for depletion and a V5 epitope for immunoblot detection (mAID-V5-Dbp9). Constructs encoding Dbp9 variants, tagged with Scarlet-I and V5 (S-V5) and under the control of an estradiol-inducible promoter, were integrated into the yeast genome. In the absence of auxin and estradiol, all strains displayed growth rates comparable to those of the parental BY4742 strain, with doubling times of approximately 2 h at 30 °C (Fig EV1B and 1C).

Auxin-induced depletion of endogenous Dbp9 caused a severe growth defect, consistent with its essential function in ribosome biogenesis. Estradiol-induced expression of S-V5-Dbp9^WT^ fully restored growth, whereas the S-V5 tag alone did not, validating the depletion and rescue system (Fig 1D and 1E). Expression of constructs lacking individual IDRs revealed markedly different effects on the ability of Dbp9 to restore growth. S-V5-Dbp9^ΔN^ fully complemented the loss of endogenous Dbp9, indicating that the N-terminal IDR is dispensable under the tested conditions. In contrast, S-V5-Dbp9^Δint^ showed delayed growth rescue, while S-V5-Dbp9^ΔC^ did not rescue at all (Fig 1D and 1E). Thus, the three IDRs contribute unequally to Dbp9 function: the C-terminal IDR is essential, whereas the N-terminal and internal IDRs are both dispensable for growth per se.

Since Dbp9 is a DEAD-box ATPase, the distinct complementation phenotypes of the different IDR deletion constructs could reflect defects in ATP hydrolysis. We therefore purified the recombinant protein variants and analyzed their ATPase activity (Fig 1F). Compared to other DDXs (Garcia & Uhlenbeck, 2008; Henn et al, 2012), Dbp9^WT^ displayed relatively low ATPase activity, which was further reduced in the presence of RNA as reported previously (Kikuma et al, 2004) (poly(U) or yeast total RNA), but also by yeast genomic DNA (gDNA) (Fig EV1D and 1E). Deletion of the N-terminal IDR had no measurable effect on ATPase activity (Fig 1F). However, deletion of the internal IDR strongly reduced ATPase activity, comparable to the catalytically inactive Dbp9^DQVD^ mutant carrying a point mutation in the catalytic ‘DEVD’ sequence of motif II (Linder & Jankowsky, 2011). Both variants also showed similar delayed growth rescue, suggesting that the functional defect of Dbp9^Δint^ phenotype can be explained by impaired ATP hydrolysis (Fig EV1F-I). Notably, deletion of the C-terminal IDR did not affect ATPase activity (Fig 1F), despite completely abolishing growth rescue (Fig 1D and 1E). The essential contribution of the C-terminal IDR therefore cannot be explained by a catalytic defect of this protein, suggesting that this region mediates an additional function required for Dbp9 activity in vivo.

### A positively charged segment of the C-terminal IDR directs nucleolar localization

IDRs of nucleolar proteins have been implicated in nucleolar targeting in yeast (Girke & Seufert, 2023; Dominique et al, 2024), raising the possibility that the C-terminal IDR is essential for Dbp9 function because it mediates nucleolar localization. We therefore examined the subcellular distribution of wild-type Dbp9 and its individual IDR deletion variants. As expected, S-V5-Dbp9^WT^ predominantly localized to the nucleolus, marked by the endogenously mNeonGreen-tagged nucleolar marker protein Mak11 (Tartakoff et al, 2021), whereas the S-V5 tag by itself was distributed throughout the cell (Fig 2A and EV2A). Dbp9^ΔN^, Dbp9^Δint^ and Dbp9^DQVD^ also localized to the nucleolus, indicating that neither the N-terminal IDR, the internal IDR nor ATPase activity are required for nucleolar retention. In contrast, Dbp9^ΔC^ was dispersed throughout the cell and did not show nucleolar enrichment. The C-terminal IDR is therefore required for Dbp9 retention in the nucleolus.

**Figure 2.**
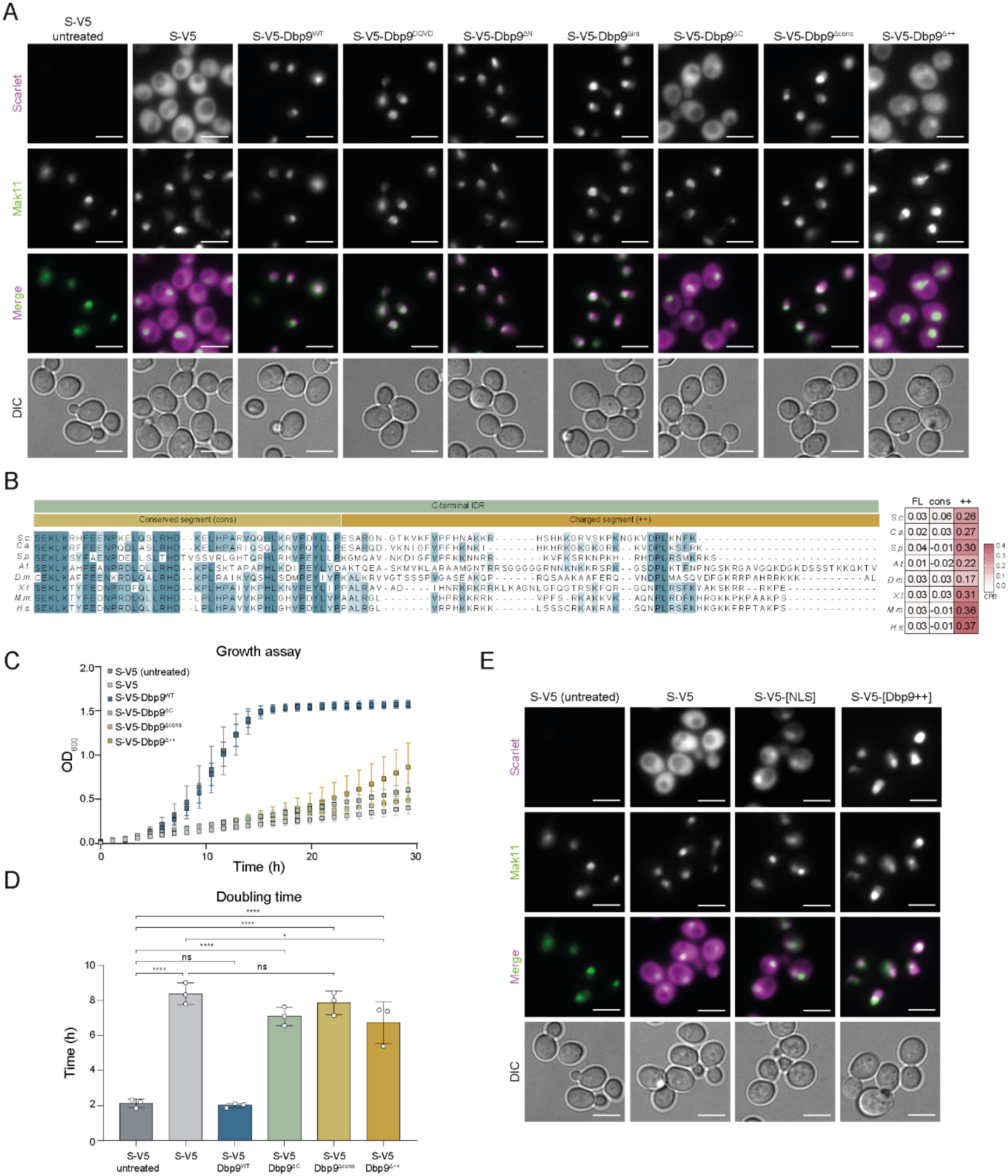
The positively charged segment of the Dbp9 C-terminal IDR is required for nucleolar localization. (A) Widefield fluorescence microscopy images showing the localization of the indicated Scarlet-V5 constructs and the nucleolar marker Mak11-mNeonGreen (n=3). Cells were imaged after 3h of induction with 100 nM estradiol. S-V5 untreated (no estradiol) serves as control. Scale bars, 5 µm. Corresponding Western blots are shown in Fig EV2A. (B) Multiple sequence alignment of the Dbp9/DDX56 C-terminal regions from S. cerevisiae (S.c), C. albicans (C.a), S. pombe (S.p), A. thaliana (A.t), D. melanogaster (D.m), X. laevis (X.l), M. musculus (M.m) and H. sapiens (H.s), generated using MAFFT (L-INS-i). The sequence-conserved and positively charged segments are indicated above the alignment. Blue shading indicates amino acid conservation, with darker shades representing higher conservation. The table shows the calculated apparent charge per residue (CPR) at pH 7 for the full-length proteins (FL) and the two C-terminal segments. (C) Growth curves at 30 °C of yeast strains expressing the indicated Scarlet-V5 constructs following depletion of endogenous Dbp9 (n = 3). A strain expressing Scarlet-V5 alone was included under induced (S-V5) and untreated (S-V5 untreated) conditions. Corresponding Western blots are shown in Fig EV2B. Growth curves of strains under untreated conditions are shown in Fig EV2C. (D) Doubling times calculated from the growth curves in C (n = 3). Statistical significance was determined by one-way ANOVA followed by Tukey’s multiple comparisons test (*, P < 0.0332; ****, P < 0.0001; ns, not significant). Bars represent mean ± SD, with individual replicates shown as dots. (E) Widefield fluorescence microscopy images showing the localization of the indicated Scarlet-V5 constructs and the nucleolar marker Mak11-mNeonGreen (n=3). Cells were imaged after 3h of induction with 400nM estradiol, S-V5 untreated (no estradiol) serves as control. Scale bars, 5 µm. Corresponding Western blots are shown in Fig EV2E.

Closer inspection of the Dbp9 C-terminal IDR revealed a modular sequence organization comprising two distinct segments: the segment proximal to the catalytic core exhibits substantial sequence conservation across several Dbp9/DDX56 orthologs from fungi, plants and metazoans, despite its predicted disorder (Fig 2B). In contrast, the distal C-terminal segment is poorly conserved at the sequence level but across evolution consistently enriched in positively charged residues, whereas the sequence-conserved segment and the full-length protein have a relatively neutral net charge (Fig 2B).

To establish the functional contributions of these two segments, we generated constructs lacking either the sequence-conserved segment (Dbp9^Δcons^) or the positively charged segment (Dbp9^Δ++^) and tested their ability to rescue yeast growth after endogenous Dbp9 depletion (Fig 2C and 2D, EV2B-D). Surprisingly, neither variant efficiently restored growth, phenocopying the deletion of the entire C-terminal IDR. However, the two segments contributed differently to Dbp9 retention in the nucleolus. Dbp9^Δcons^ showed nucleolar localization comparable to Dbp9^WT^, whereas Dbp9^Δ++^ was dispersed throughout the cell, similar to Dbp9^ΔC^ (Fig 2A). These findings indicate that the positively charged segment is required for correct nucleolar localization, while the sequence-conserved segment must serve an additional essential function independent of nucleolar targeting.

Positively charged sequences are also characteristic of nuclear and nucleolar localization signals (NLSs and NoLSs), for example in the well-studied NLS of the Simian Virus 40 (SV40) (Yoneda et al, 1988; Scott et al, 2010; Martin et al, 2015; Lange et al, 2007). This raises the question of whether the Dbp9 charged segment mediates general nuclear import or, more specifically, promotes nucleolar enrichment. To distinguish these possibilities, we fused the charged segment [Dbp9++] to Scarlet-V5 (S-V5) and compared its localization with that of S-V5 alone or fused to the canonical SV40 NLS ([NLS]). S-V5-Dbp9[++] showed clear nucleolar enrichment, whereas S-V5 remained diffuse, and S-V5-[NLS] localized in the nucleus without clear nucleolar retention (Fig 2E and EV2E). The positively charged segment of Dbp9 is therefore both necessary for Dbp9 nucleolar localization, and sufficient to direct a heterologous protein to the nucleolus, rather than merely serving as a generic nuclear targeting signal.

### The positively charged segment promotes RNA-dependent condensation and enhances RNA binding

The positively charged IDR segment of Dbp9 may promote nucleolar enrichment through multivalent interactions with RNA, which can also drive biomolecular condensation (King et al, 2024; Ukmar-Godec et al, 2019). We therefore tested whether Dbp9 forms RNA-dependent condensates and which of its IDRs contribute to this process. Recombinant Dbp9^WT^ readily formed condensates in vitro in the presence of RNA, whereas only a few small droplets were observed in the absence of RNA (Fig EV3A and 3B). Deletion of the N-terminal or internal IDRs did not significantly alter RNA-dependent condensation, whereas deletion of the C-terminal IDR strongly impaired condensate formation (Fig EV3A and 3B).

The two C-terminal segments differ in charge and nucleolar localization, prompting us to test whether they also contribute differently to RNA-dependent condensation (Fig 3A and 3B). Dbp9^Δcons^ retained the ability to form condensates, although slightly higher protein concentrations were required than for Dbp9^WT^ (saturation concentration at 100 mM salt around 3 µM for Dbp9^Δcons^ and 2 µM for Dbp9^WT^ respectively). By contrast, condensation of Dbp9^Δ++^ was strongly impaired, comparable to Dbp9^ΔC^ (Fig 3A and 3B, EV3C-E). Thus, the positively charged segment is the primary determinant of RNA-dependent condensation within the C-terminal IDR.

**Figure 3.**
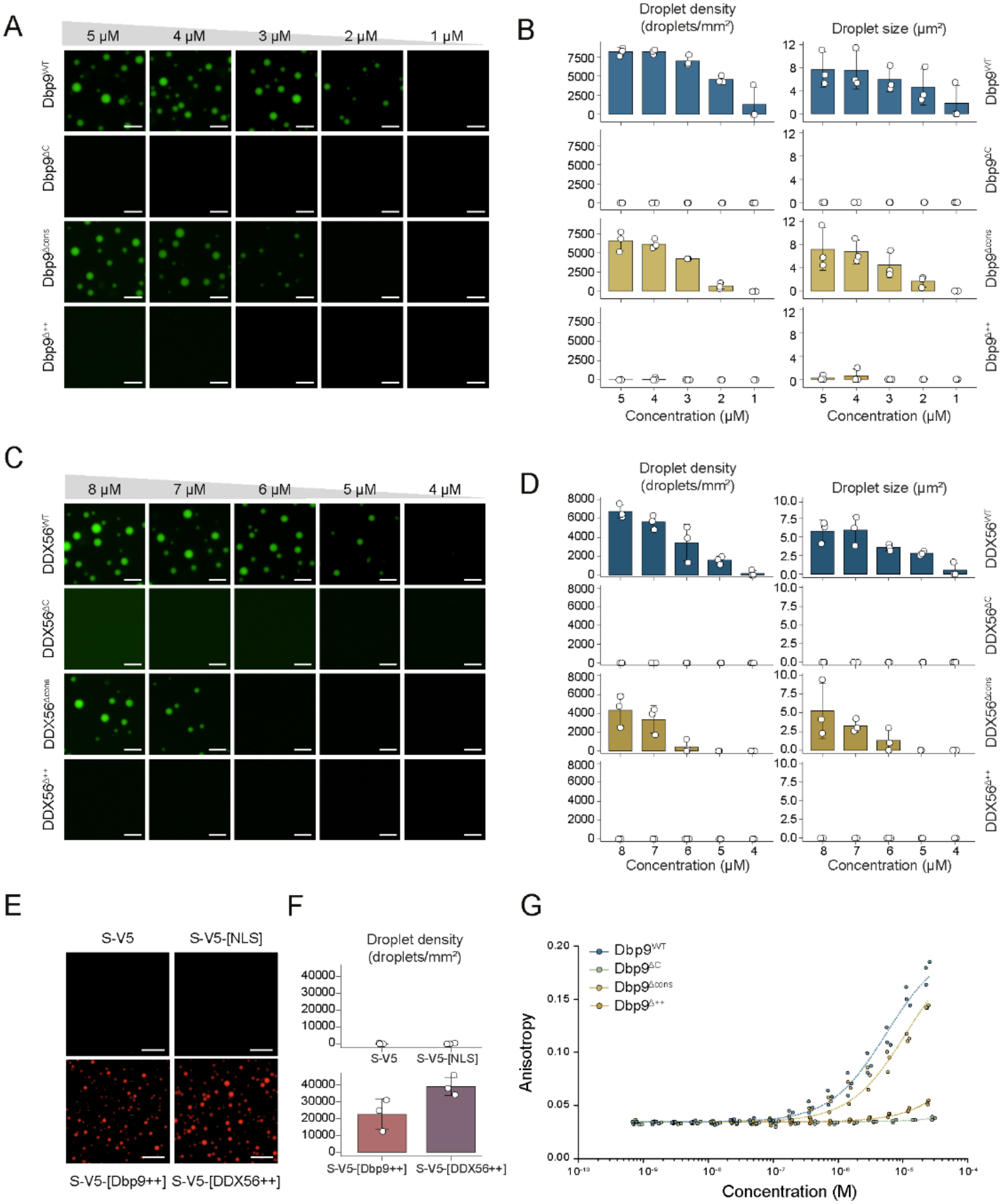
The positively charged C-terminal segment promotes condensation and RNA binding. (A) Fluorescence microscopy images of in vitro condensation assays with purified Dbp9 variants at protein concentrations ranging from 5-1 µM at 100 mM NaCl. Coomassie-stained SDS–PAGE gels of the purified proteins are shown in Fig EV3E. (B) Quantification of droplet density and size for Dbp9 variants shown in A. (C) Fluorescence microscopy images of in vitro condensation assays with purified DDX56 variants at protein concentrations ranging from 8-4 µM. Coomassie-stained SDS–PAGE gels of the purified proteins are shown in Fig EV3F. (D) Quantification of droplet density and size for DDX56 variants shown in C. (E) Fluorescence microscopy images of in vitro condensation assays with the indicated Scarlet-V5 fusion proteins (10 µM) in the presence of poly(U) RNA, 50 mM NaCl and 6.5% PEG at pH 6.0. Images are representative of three independent experiments. Scale bar, 10 µm. Coomassie-stained SDS–PAGE gels of the purified proteins are shown in Fig EV3G. (F) Quantification of droplet density and size for the Scarlet-V5 constructs shown in E. (G) Fluorescence polarization analysis of Dbp9^WT^ and the indicated deletion variants binding to 5-FAM-labeled 18U RNA (n = 3). Anisotropy is plotted against protein concentration (µM). Solid lines represent fits to a quadratic 1:1 binding model accounting for ligand depletion. Individual replicates are shown as dots. A representative Coomassie-stained SDS–PAGE gel of purified proteins is shown in Fig EV3E. Data information: In (A, C) all condensation assays are done in the presence of poly(U) RNA and 100 mM NaCl. 1% of ATTO488-labeled protein was added to each reaction. Images are representative of three independent experiments. Scale bars, 10 µm. In (B, D, F), droplet density is expressed as droplets/mm² and droplet area in µm². Data represent mean ± SD with individual replicate means shown as dots (n=3).

Although the positively charged C-terminal segment of Dbp9 is poorly conserved at the sequence level, its enrichment in positively charged residues is maintained in the human ortholog DDX56 (Fig 2B). We therefore examined whether this segment also contributes to RNA-dependent condensation in DDX56. In the presence of RNA, recombinant DDX56^WT^ formed condensates in vitro at a saturation concentration of approximately 5 μM (Fig 3C and 3D, EV3F). Like for Dbp9, deletion of either the entire C-terminal IDR (DDX56^ΔC^) or the positively charged segment (DDX56^Δ++^) completely abolished condensation in the tested conditions, whereas deletion of the sequence-conserved region (DDX56^Δcons^) only mildly impaired condensate formation (Fig 3C and 3D).

Interestingly, the charged segments of both Dbp9 and DDX56 were also sufficient to promote condensation when transferred to a heterologous protein. Scarlet-V5 fusion proteins with either [Dbp9++] or [DDX56++] formed condensates in vitro, whereas S-V5 alone or S-V5 fused to the SV40 NLS did not (Fig 3E and 3F, EV3G). These results suggest a conserved role for the positively charged C-terminal segments of Dbp9 and DDX56 as the primary driver of condensation, despite their substantial sequence divergence.

Because Dbp9 condensation depended strongly on RNA, we examined whether the positively charged segment contributes to RNA binding. In vitro RNA-binding assays showed that Dbp9^WT^ and Dbp9^Δcons^ bound RNA with comparable affinity, whereas Dbp9^ΔC^ or Dbp9^Δ++^ showed substantially reduced RNA binding (Fig 3G). The positively charged segment of Dbp9 – and likely also DDX56 – therefore enhances RNA association, providing a potential molecular basis for its contribution to multivalency and RNA-dependent condensation. The same segment is required for nucleolar localization of Dbp9, suggesting that RNA-mediated multivalent interactions and condensation may contribute to its enrichment within the nucleolar environment.

### RNA-dependent condensation is a shared property of yeast nucleolar DDXs

The conserved contribution of the positively charged segments of Dbp9 and DDX56 to RNA-dependent condensation prompted us to examine whether similar physicochemical features and condensation behavior are shared by other nucleolar DDXs. We therefore analyzed eight yeast nucleolar DDX proteins (Dbp9 and in addition Dbp3, Fal1, Has1, Spb4, Dbp4, Dbp7 and Dbp2) involved in different stages of ribosome biogenesis, comparing their predicted disorder, sequence conservation and the distribution of positively and negatively charged residues to their respective human orthologs. Although these regions varied substantially in length and sequence, all contained segments enriched in charged residues (Fig EV4A). In several DDX proteins, these residues formed characteristic charge patterns that were conserved in their human orthologs. For example, Dbp4 and Spb4 display alternating positive and negative patches in their C-terminal IDRs (Fig EV4A). Thus, conservation of such physicochemical features, despite divergence in primary sequence, is not restricted to Dbp9 and DDX56, but extends to other orthologs of the DDX family.

Despite their widespread enrichment in charged residues, the IDRs of the eight DDXs differed considerably in their predicted ability to form self-interactions. Among the DDX proteins examined, only the IDR of Dbp2 was predicted to facilitate attractive self-interactions (Fig 4A), consistent with Dbp2 being the only recombinant protein to form condensates in vitro in the absence of RNA (Fig 4B and 4C). Dbp2 also formed condensates in the presence of RNA, albeit only at a higher protein concentration threshold (Fig EV4B and EV4C). In contrast, all other tested DDX proteins formed condensates only in the presence of RNA (Fig 4B and 4C, EV4D). This suggests that RNA-mediated interactions with their charged IDRs may promote condensation of these proteins, even when their individual IDRs are not predicted to favor self-interactions. These findings indicate that RNA-dependent condensation is a common biochemical property among nucleolar DDXs. Whether the charged regions contribute directly to condensation, as demonstrated for Dbp9 and DDX56, remains to be established.

**Figure 4.**
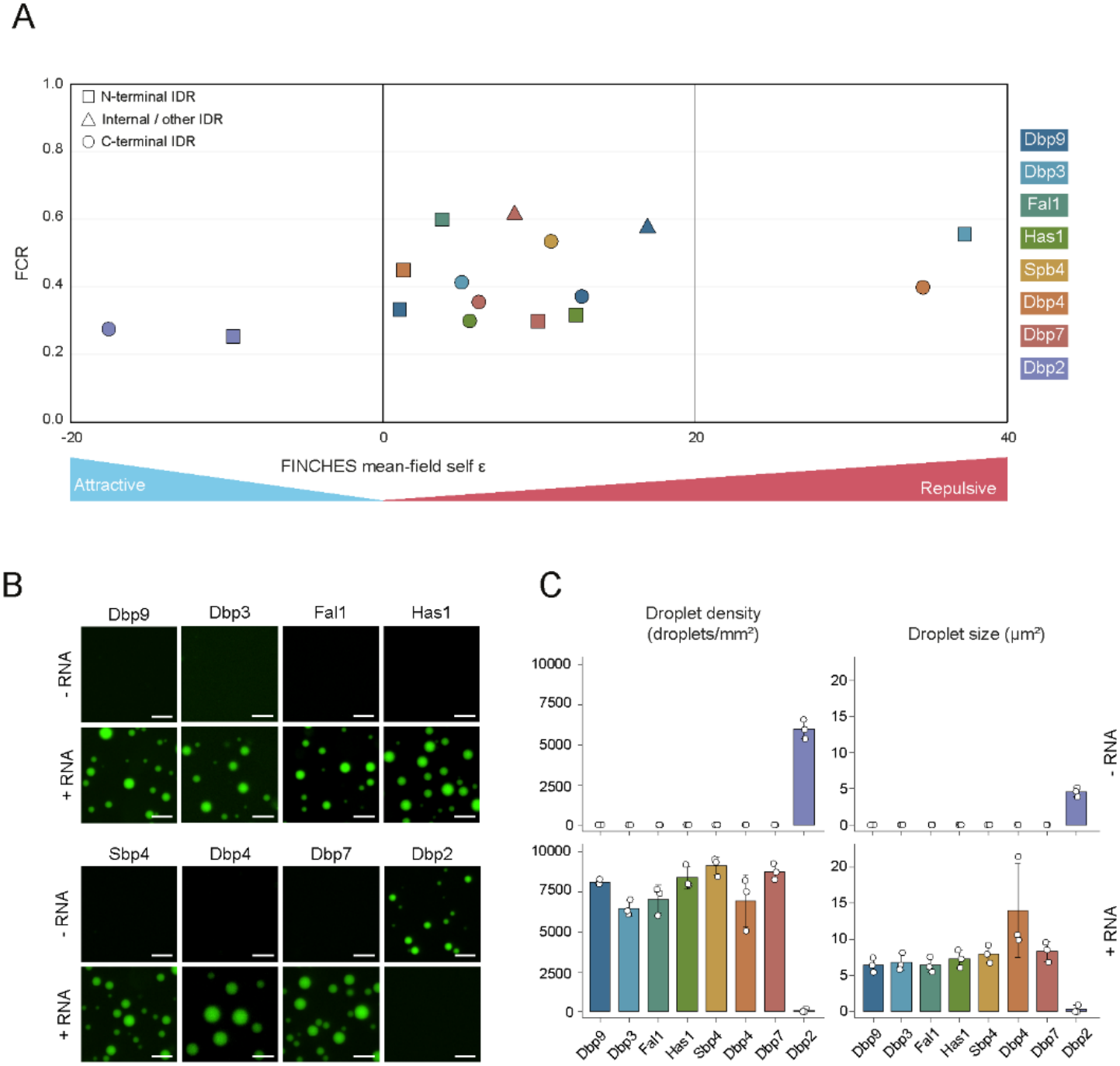
RNA-dependent condensation is a shared property of nucleolar DDXs. (A) Fraction of charged residues (FCR) plotted against the FINCHES-predicted mean-field self-interaction parameter (ε) for individual IDRs of S. cerevisiae DEAD-box ATPases. Colors indicate individual DDXs, while symbols distinguish N-terminal (squares), internal (triangles), and C-terminal (circles) IDRs. Negative and positive ε values indicate predicted net attractive and repulsive self-interactions, respectively. (B) Fluorescence microscopy images of in vitro condensation assays with purified yeast DDXs in the absence and presence of poly(U) RNA, at pH 7.0 and 100 mM NaCl. 5 µM of protein were used, with 1% ATTO488-labeled protein added to each reaction. Images are representative of three independent experiments. Scale bars, 15 µm. Coomassie-stained SDS–PAGE gels of the purified proteins are shown in Fig EV4D. (C) Quantification of droplet density and size for all DDXs shown in B. Droplet density is plotted as droplets/mm² and droplet area in µm². Data represent mean ± SD of three independent replicates, with individual replicate means shown as dots.

### The two C-terminal IDR segments are essential for efficient 60S ribosome biogenesis

The inability of Dbp9^Δ++^ and Dbp9^Δcons^ to rescue cell growth suggested that both segments contribute to the essential function of Dbp9 in ribosome biogenesis. To characterize the consequences of acute Dbp9 loss for ribosome biogenesis, we first examined the subcellular localization of ribosomal proteins Rpl5 and Rps2, established readouts of ribosomal subunit biogenesis defects (Altvater et al, 2012). Acute depletion of Dbp9 caused pronounced mislocalization of the 60S ribosomal protein Rpl5 to the nucleolus, consistent with impaired maturation and nucleolar release of pre-60S particles (Fig 5A and EV5A). In contrast, the distribution of the 40S ribosomal protein Rps2 remained largely unaffected. These findings are consistent with a specific defect in 60S subunit biogenesis.

**Figure 5.**
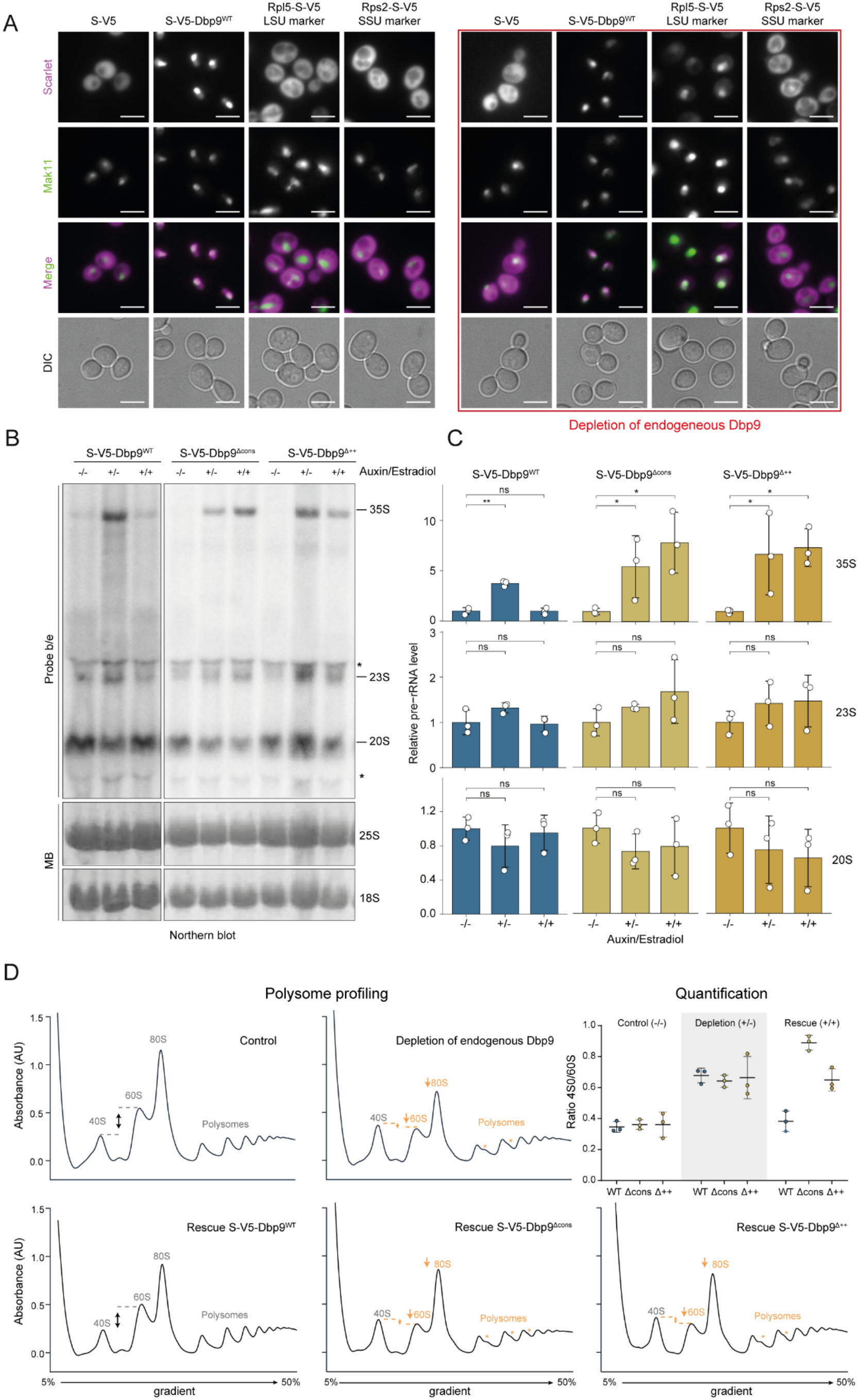
Both C-terminal IDR segments are essential for efficient 60S ribosome biogenesis. (A) Representative widefield fluorescence microscopy images showing the localization of Scarlet-V5-tagged Rpl5 (LSU, 60S) and Rps2 (SSU, 40S) before (left) and after depletion of endogenous Dbp9 (right, red box). Cells were imaged after 3 h of induction with 100 nM estradiol, with or without 50 µM 5-Ph-IAA. Mak11-mNeonGreen serves as a nucleolar marker. Scale bar, 5 µm. Images are representative of three independent experiments. Corresponding Western blot is shown in Fig EV5A. (B) Representative Northern blot analysis of pre-rRNA processing following Dbp9 depletion and rescue with the indicated constructs. Untreated (−/−), depletion (+/−) and rescue (+/+) conditions are indicated. Hybridization was performed using probes b and e as described in Aquino et al. (2021). Methylene blue (MB) staining serves as a loading control; asterisks indicate background signals from mature 25S and 18S rRNA. The experiment was performed in three independent biological replicates. Representative Western blot is shown in Fig EV5B. (C) Quantification of 35S, 23S and 20S pre-rRNA levels from the Northern blots in B, normalized to the corresponding mature 18S rRNA signal detected by methylene blue staining, and expressed relative to the mean control value of the respective strain and pre-rRNA species. Bars represent mean ± SD of three biological replicates, with individual replicates shown as dots. Statistical significance was assessed separately for each strain and pre-rRNA species using one-way repeated-measures ANOVA on log-transformed, 18S-normalized values, followed by Dunnett-adjusted comparisons against the corresponding control. (*, P < 0.05; **, P < 0.01; ns, not significant). (D) Representative polysome profiles of yeast strains depleted of endogenous Dbp9 and expressing the indicated rescue constructs. Whole-cell lysates were separated on 5–50% sucrose gradients, and absorbance was monitored at 260 nm. The 40S, 60S, 80S and polysome peaks are indicated. Asterisks mark half-mer peaks. Profiles are representative of three independent experiments. Quantification of the 40S/60S peak-area ratio from the polysome profiles is shown on the right upper corner (n = 3). Bars represent mean ± SD, with individual replicates shown as dots. Representative Western blot is shown in Fig EV5B (same samples as used for the Northern Blot).

To characterize this defect further and assess the contributions of the two C-terminal segments to ribosome biogenesis, we analyzed pre-rRNA processing in Dbp9 depletion and rescue strains by Northern blotting (Fig 5B and 5C, EV5B). In yeast, production of ribosomal RNA starts with the transcription of a long polycistronic 35S pre-rRNA, which is co-transcriptionally processed through successive intermediates to produce the mature 18S rRNA of the small and the 5.8S and 25S rRNAs of the large ribosomal subunit (Koš & Tollervey, 2010; Fernández-Pevida et al, 2015). Acute depletion of Dbp9 caused pronounced accumulation of the 35S pre-rRNA precursor, accompanied by a modest increase in the levels of aberrant 23S pre-rRNA and a slight reduction in 20S pre-rRNA, neither of which reached statistical significance (Fig 5B and 5C). These changes are consistent with previously reported pre-rRNA processing defects upon loss of Dbp9 (Daugeron et al, 2001). Expression of Dbp9^WT^ largely restored the normal pre-rRNA processing pattern, whereas Dbp9^Δcons^ or Dbp9^Δ++^ failed to rescue pre-rRNA processing defects, with persistently elevated levels of 35S pre-rRNA (Fig 5B and 5C).

Defective pre-rRNA processing would be expected to compromise the production of mature ribosomal subunits. Indeed, polysome profiling revealed a pronounced reduction in the free 60S subunit peak and an increased 40S/60S ratio (from ∼ 0.45 to 0.7) following Dbp9 depletion (Fig 5D, EV5B). These changes were detectable after only 1 h of acute Dbp9 depletion, whereas previous studies used 6–18 h depletion (Daugeron et al, 2001), indicating that loss of Dbp9 rapidly compromises 60S subunit availability. As reported previously (Daugeron et al, 2001), Dbp9-depleted cells also accumulate half-mer polysomes, reflecting a buildup of 40S-containing translation initiation complexes when 60S subunits become limiting for subunit joining.

Expression of Dbp9^WT^ restored the 60S and 80S populations, reduced the 40S/60S ratio toward control levels, and largely eliminated the half-mer phenotype (Fig 5D). By contrast, neither Dbp9^Δcons^ nor Dbp9^Δ++^ restored normal polysome profiles, retaining the characteristic reduction in 60S abundance and accumulation of half-mers. Together, these findings establish that both C-terminal IDR segments are required for efficient 60S ribosome biogenesis.

### The sequence-conserved segment contributes to a predicted Dbp9–Rpl3 interaction interface

The inability of Dbp9^Δcons^ to support 60S ribosome biogenesis, despite intact ATPase activity, RNA binding and nucleolar localization, suggested that the sequence-conserved segment contributes to a distinct, essential molecular function. Comparison of the Dbp9^WT^ and Dbp9^Δcons^ interactomes by mass spectrometry revealed changes in the association of Dbp9 with several factors involved in both 40S and 60S subunit biogenesis, without revealing a clear pattern indicative of a specific assembly step or pre-ribosomal intermediate (Fig EV5C-F). For a more targeted approach, we reasoned that the sequence conservation of this segment might reflect its involvement in specific protein interactions required during ribosome assembly. To identify potential interaction partners, we performed an AlphaFold interaction screen of Dbp9 against 525 proteins involved in ribosome biogenesis or associated with the nucleolus. The highest-ranking candidate was Rpl3 (uL3), an essential protein of the large ribosomal subunit incorporated early during 60S subunit assembly (Fig 6A and 6B, EV6A) which is significantly reduced in the interactome of Dbp9^Δcons^ compared to Dbp9^WT^ (Fig EV5D). Notably, in the predicted complex, the sequence-conserved segment of the C-terminal tail, together with residues of the adjacent folded ATPase core, forms a putative Rpl3-binding pocket (Fig 6B and EV6B). A reciprocal screen using Rpl3 as the query against the same protein set likewise identified Dbp9 as the highest-ranking interaction candidate (Fig 6A, 6B and Fig EV6A). A recent proximity labeling study using Rpl3 as bait identified Dbp9 among the enriched proteins, further supporting Rpl3 as a potential interaction partner of Dbp9 (Favre et al, 2026). Given that only a few residues of the sequence-conserved segment contribute directly to the predicted Rpl3-Dbp9 interaction and thus may not fully explain the functional importance of this segment, this interaction provided a compelling starting point for investigating the function of Dbp9-[cons].

**Figure 6.**
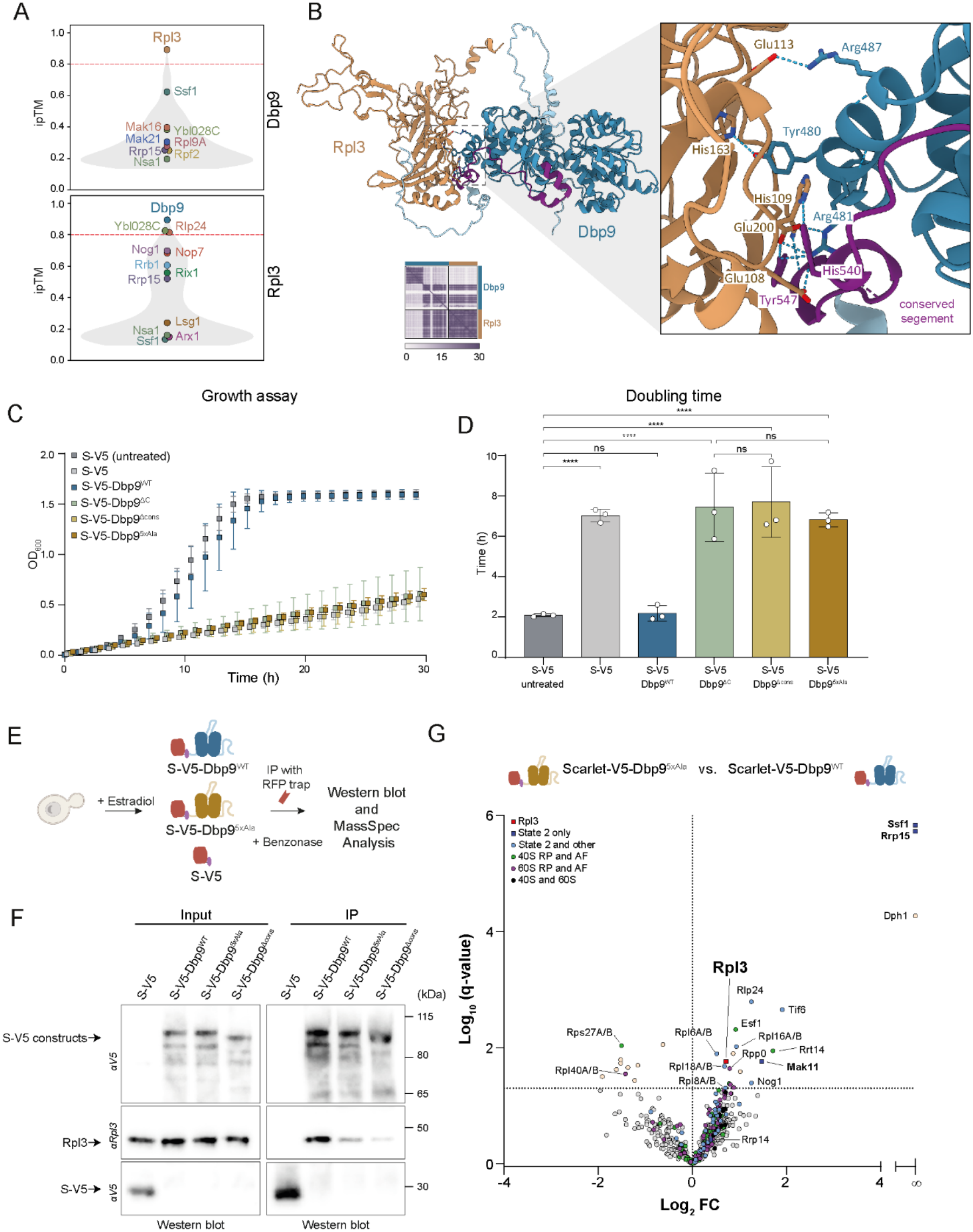
The conserved C-terminal segment of Dbp9 contributes to its association with Rpl3. (A) Reciprocal AlphaFold-Multimer interaction screens of Dbp9 (UniProt: Q06218, upper panel) and Rpl3 (UniProt: P14126, lower panel) against 525 yeast nucleolar and ribosome-biogenesis factors. Predicted complexes are ranked by interface predicted template modeling (iPTM) score, with 0.8 indicated as a reference threshold. Proteins with the highest numbers of reported physical interactions in SGD are highlighted. Additional prediction confidence metrics are shown in Fig EV6A and in table S5. (B) AlphaFold-Multimer model of the predicted Dbp9–Rpl3 complex, showing Rpl3 in orange and the Dbp9 catalytic core, IDRs and sequence-conserved segment in dark blue, light blue and purple, respectively. Residues predicted to contribute to the interaction through hydrogen bonds or salt bridges are indicated. The corresponding predicted aligned error (PAE) plot is shown below. (C) Growth curves at 30 °C of yeast strains expressing the indicated Scarlet-V5 constructs following depletion of endogenous Dbp9 (n = 3). The corresponding Western blots are shown in Fig EV6C. Growth curves of strains under untreated conditions are shown in Fig EV6D (D) Corresponding doubling times calculated from the growth curves in C (n = 3). Statistical significance was determined by one-way ANOVA followed by Tukey’s multiple comparisons test. Bars represent mean ± SD, with individual replicates shown as dots. (E) Schematic of the immunoprecipitation workflow. Scarlet-V5, Scarlet-V5-Dbp9^WT^ and Scarlet-V5-Dbp9^5xAla^ were expressed in yeast following estradiol induction. Cell lysates were treated with Benzonase, and proteins were immunoprecipitated using magnetic RFP-Trap beads for Western blotting (F) and mass spectrometry (G). (F) Western blot analysis of input and immunoprecipitated samples from E. Anti-V5 and anti-Rpl3 antibodies were used to detect the bait proteins and co-purifying Rpl3, respectively. Scarlet-V5 alone served as a negative control. (G) Volcano plot comparing proteins co-immunoprecipitated with Scarlet-V5-Dbp9^WT^ and Scarlet-V5-Dbp9^5xAla^, analyzed by mass spectrometry (n = 3 independent biological replicates). The x-axis shows the log₂ fold change (WT/5xAla), and the y-axis shows −log₁₀(q-value). The horizontal dotted line indicates the significance threshold (q = 0.05). Selected early pre-60S assembly factors, including those associated with State 2 (PDB: 6C0F (Sanghai et al, 2018)) and State E (PDB: 6ELZ (Kater et al, 2017)), are highlighted.

To directly test the functional importance of the predicted Dbp9-Rpl3 interface, we substituted the five residues predicted to contribute to the interface with alanine (Dbp9^5xAla^). This mutant failed to rescue growth following depletion of endogenous Dbp9 (Fig 6C and 6D, EV6C-E). Importantly, Dbp9^5xAla^ retained nucleolar localization comparable to Dbp9^WT^ or Dbp9^Δcons^, indicating that the growth defect was not caused by loss of nucleolar enrichment (Fig EV6F). To experimentally assess the predicted interaction between Dbp9 and Rpl3, we immunoprecipitated S-V5-Dbp9^WT^ and S-V5-Dbp9^5xAla^ from yeast cells and analyzed co-purifying proteins. Samples were treated with Benzonase before and during immunoprecipitation to minimize nucleic acid-mediated interactions (Fig 6E, EV5C). Western blot analysis revealed substantially reduced co-purification of Rpl3 with Dbp9^5xAla^ and Dbp9^Δcons^ compared to Dbp9^WT^ (Fig 6F), supporting a role for the predicted interface in Dbp9 association with Rpl3.

### The predicted Dbp9–Rpl3 interaction interface is important for 60S ribosome biogenesis

To investigate whether disruption of the interface also affects association of Dbp9 with other ribosome assembly factors and its broader interaction network, we analyzed co-purifying proteins by mass spectrometry. Comparison of the Dbp9^WT^ and Dbp9^5xAla^ interactomes identified a subset of proteins preferentially associated with Dbp9^WT^, including Rpl3 and the early nucleolar pre-60S assembly factors Ssf1, Rrp15 and Mak11 (Fig 6G, EV6G). Notably, all three assembly factors were also enriched in an Rpl3 proximity labeling experiment (Favre et al, 2026). These factors are in close spatial proximity to Rpl3 in the structure of the early pre-60S State 2 intermediate (PDB: 6C0F) (Sanghai et al, 2018), which represents one of the earliest stages of stable Rpl3 incorporation, concomitant with stabilization of domain VI of the 25S pre-rRNA (Fig EV7A). Ssf1, Rrp15, and Mak11 are subsequently released or reorganized as the particle progresses toward later nucleolar intermediates (Fig EV7A and EV7B). Their preferential co-purification with Dbp9^WT^ is therefore consistent with Dbp9 being associated with pre-60S particles at a similar stage of maturation. These findings suggest that the predicted Dbp9-Rpl3 interaction interface functions during very early stages of pre-60S maturation.

The reduced association of Dbp9^5xAla^ with early pre-60S assembly factors, together with its inability to support cell growth, suggested that the predicted Dbp9–Rpl3 interaction interface contributes to Dbp9 function during 60S maturation. To assess the functional consequences of disrupting this interface, we examined pre-rRNA processing in cells expressing Dbp9^5xAla^ and depleted of endogenous Dbp9 (Fig 7A and B). In contrast to Dbp9^WT^, Dbp9^5xAla^ failed to rescue the pre-rRNA processing defects, with persistently elevated levels of 35S pre-rRNA similar to Dbp9^Δcons^ (Fig 7A and 7B and Fig 5B and 5C).

**Figure 7.**
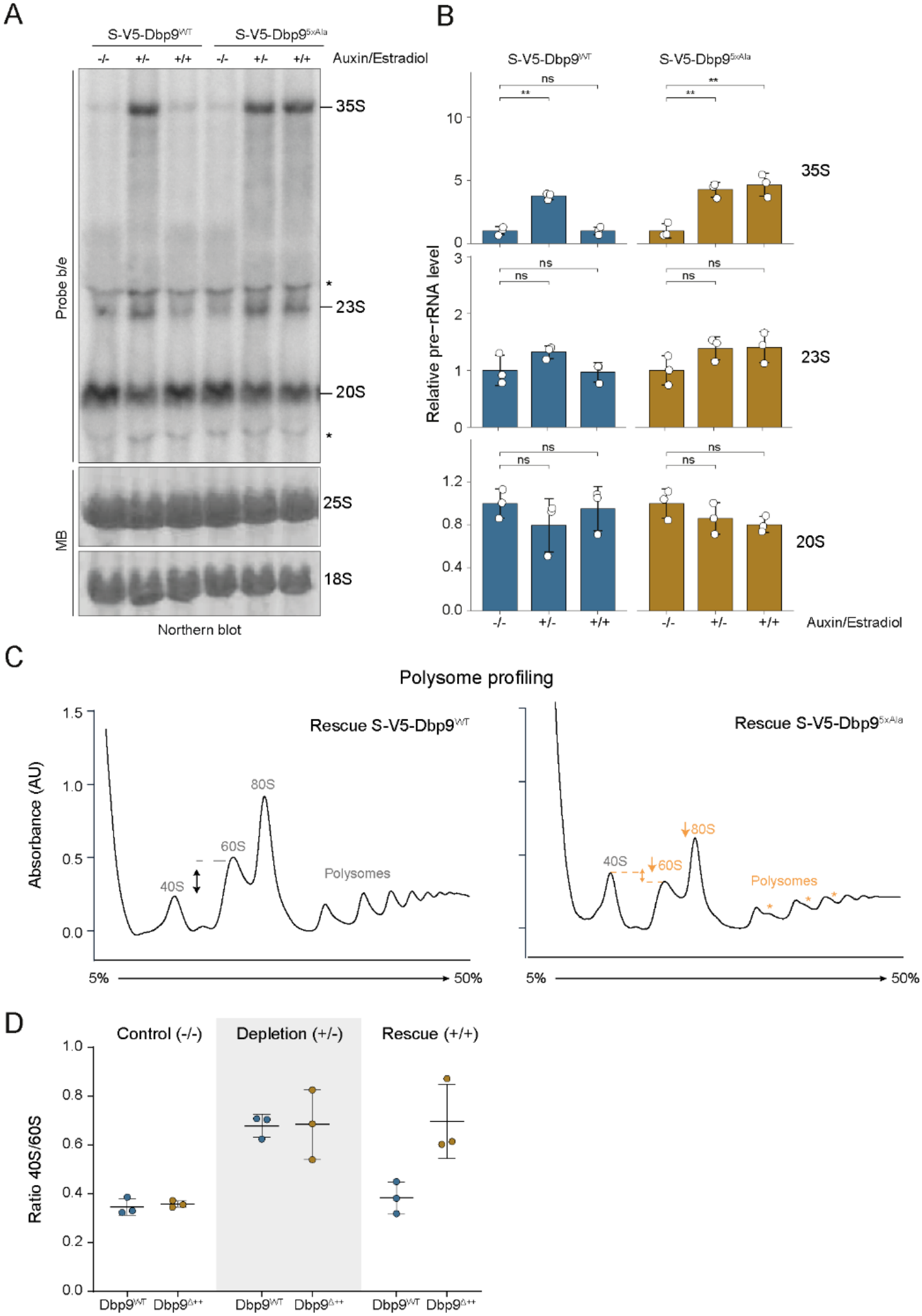
Disruption of the predicted Dbp9–Rpl3 interaction interface impairs 60S ribosome biogenesis. (A) Representative Northern blot analysis of pre-rRNA processing following Dbp9 depletion and rescue with the indicated constructs. Control (−/−), depletion (+/−) and rescue (+/+) conditions are indicated. Hybridization was performed using probes b and e as described in Aquino et al. (2021). Methylene blue (MB) staining serves as a loading control; asterisks indicate background signals from mature 25S and 18S rRNA. The experiment was performed in three independent biological replicates. The corresponding Western blot is shown in Fig EV5B. (B) Quantification of 35S, 23S and 20S pre-rRNA levels from the Northern blots in A, normalized to the corresponding mature 18S rRNA signal detected by methylene blue staining, and expressed relative to the mean control value of the respective strain and pre-rRNA species. Bars represent mean ± SD of three biological replicates, with individual replicates shown as dots. Statistical significance was assessed separately for each strain and pre-rRNA species using one-way repeated-measures ANOVA on log-transformed, 18S-normalized values, followed by Dunnett-adjusted comparisons against the corresponding control (*, P < 0.05; **, P < 0.01; ns, not significant). (C) Representative polysome profiles of yeast strains depleted of endogenous Dbp9 and expressing the indicated rescue constructs. Whole-cell lysates were separated on 5–50% sucrose gradients, and absorbance was monitored at 260 nm. The 40S, 60S, 80S and polysome peaks are indicated. Asterisks mark half-mer peaks. Profiles are representative of three independent experiments. The corresponding Western blot is shown in Fig EV5B. (D) Quantification of the 40S/60S peak-area ratio from the polysome profiles in B (n = 3). Bars represent mean ± SD, with individual replicates shown as dots.

Consistent with the observed pre-rRNA processing defects, polysome profiling further revealed that Dbp9^5xAla^ also failed to restore normal 60S subunit production, retaining the characteristic reduction in 60S subunit abundance, elevated 40S/60S ratio and accumulation of half-mer polysomes observed upon Dbp9 depletion (Fig 7C and 7D). The reduced association of Dbp9^5xAla^ with Rpl3 and early pre-60S assembly factors, together with its deficit in pre-rRNA processing and 60S subunit production, establishes the functional importance of the predicted Dbp9–Rpl3 interaction interface during early 60S ribosome biogenesis.

### The functional organization of the Dbp9 C-terminal region is conserved in its human ortholog DDX56

The C-terminal IDR of human DDX56 shares the modular organization of yeast Dbp9, comprising a sequence-conserved segment and an adjacent positively charged, condensation-promoting region whose primary sequence has diverged (Fig 2B and 3C-F). We therefore asked whether the predicted Rpl3 interaction interface and the nucleolar targeting function of the positively charged segment are conserved in human DDX56.

We first examined whether the predicted Dbp9–Rpl3 interaction interface is conserved in human DDX56. AlphaFold-based interaction modeling predicted that human DDX56 associates with human RPL3 and its paralog RPL3L through a C-terminal interface resembling that of yeast Dbp9 (Fig 8A and 8B, EV8). To experimentally test the contribution of this interface, we introduced alanine substitutions into DDX56 (DDX56^4xAla^) for residues predicted to mediate the interaction and examined RPL3 co-purification with DDX56 by affinity pulldown and western blot analysis (Fig 8C). DDX56^4xAla^ showed reduced association with RPL3 compared with DDX56^WT^, supporting a conserved role of this interface in DDX56–RPL3 association.

**Figure 8.**
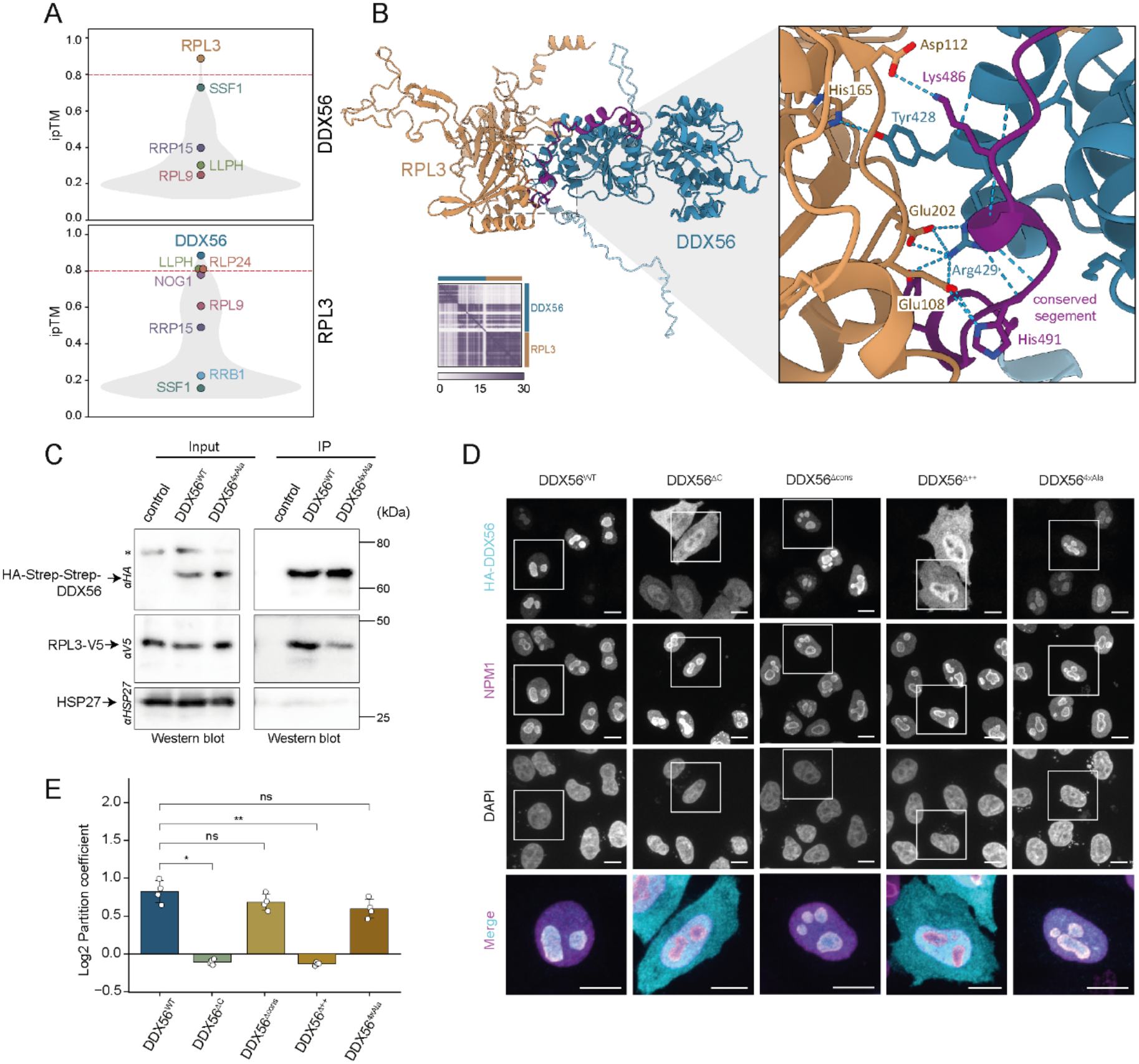
The functional organization of the Dbp9 C-terminal region is conserved in its human ortholog DDX56. (A) Reciprocal AlphaFold-Multimer interaction screens of DDX56 (UniProt: Q9NY93, upper panel) and RPL3 (UniProt: P39023, lower panel) against 1026 human nucleolar and ribosome-biogenesis factors. Predicted complexes are ranked by interface predicted template modeling (iPTM) score, with 0.8 indicated as a reference threshold. Selected proteins are highlighted. Additional prediction confidence metrics are shown in Fig EV8 and in table S6. (B) AlphaFold-Multimer model of the predicted DDX56-RPL3 complex, showing RPL3 in orange and the DDX56 catalytic core, IDRs and sequence-conserved segment in dark blue, light blue and purple, respectively. Residues predicted to contribute to the interaction through hydrogen bonds or salt bridges are indicated. The corresponding predicted aligned error (PAE) plot is shown below. A highly similar interface is predicted for the complex between DDX56 and the paralog RPL3L. (C) Representative Western blot analysis of input and affinity-purified samples from HelaK cells transiently expressing Rpl3-V5 and the indicated HA-Strep-Strep tagged DDX56 variant. Cells expressing only the HA-Strep-Strep tag were used as a negative control. The asterisk indicates an unspecific signal. HSP27 was used as a loading control. (D) Representative spinning-disk confocal fluorescence microscopy images showing the localization of the indicated HA-DDX56 constructs and the nucleolar marker NPM1. Cells were imaged 24 h post-transfection. Scale bars, 10 µm. Images are representative of four independent experiments. (E) Quantification of the log_2_ nucleolar partition coefficient of the HA-DDX56 constructs, calculated as the ratio of mean nucleolar to mean nucleoplasmic fluorescence intensity. Data represent mean ± SD of four independent replicates, with individual replicate means shown as dots. Statistical significance was determined using two-sided paired Student’s t-tests on replicate-level means from four independent biological replicates, with Holm–Bonferroni correction.

The positively charged C-terminal segments of Dbp9 and DDX56 both promote RNA-dependent condensation in vitro (Fig 3C-F). As this segment is also required for nucleolar localization of yeast Dbp9, we examined whether its localization function is conserved in human DDX56. Immunofluorescence analysis of human cells expressing different DDX56 variants revealed that deletion of the positively charged segment strongly reduced nucleolar enrichment of DDX56 (Fig 8D and 8E), closely resembling the localization defect observed for yeast Dbp9^Δ++^. Thus, the positively charged C-terminal segment has a function in nucleolar targeting that is conserved between yeast and human cells.

Together, these findings reveal a conserved functional organization of the C-terminal regions of yeast Dbp9 and its human ortholog DDX56. In both proteins, a positively charged C-terminal segment promotes multivalent interactions and condensation in the presence of RNA, and is required for nucleolar localization, despite divergence in its primary sequence. In addition, structural predictions identify a similar Rpl3-binding interface in both proteins, to which residues from the adjacent sequence-conserved segment contribute. Thus, distinct molecular features of the C-terminal region contributing to nucleolar localization and Rpl3 association have been maintained throughout evolution.

## Discussion

Our findings identify the C-terminal IDR of Dbp9 as a modular region containing two essential segments that contribute complementary activities to 60S ribosome biogenesis. A positively charged segment promotes condensation and nucleolar localization, whereas an adjacent sequence-conserved segment contributes to formation of a putative Rpl3 interaction interface, and thereby to association with pre-60S particles. Intriguingly, both C-terminal segments and the putative Rpl3 interface are essential for ribosome biogenesis and yeast growth, and the modular architecture of the IDR including the RPL3 interaction site is conserved in the human ortholog DDX56.

Positively charged IDRs have increasingly been implicated in nucleolar localization and organization (Scott et al, 2010; Martin et al, 2015). In yeast, lysine-rich KKE/D domains of small nucleolar RNP (snoRNP) proteins promote their accumulation near nascent rRNA and contribute to nucleolar compaction and retention of ribosome-biogenesis factors under conditions of reduced ribosome assembly (Dominique et al, 2024). Similarly, the positively charged segment of Dbp9 may promote nucleolar enrichment through multivalent interactions with RNA. Its ability to enhance RNA binding and promote condensation in vitro suggests that such interactions could favor partitioning into, and potentially retention within, the RNA-rich nucleolar environment. In addition, the charged segment may also contribute directly to interactions with pre-rRNA within assembling ribosomal particles. The corresponding charged segment of human DDX56 similarly promotes both nucleolar enrichment and RNA-dependent condensation despite substantial sequence divergence. Moreover, other yeast nucleolar DDXs contain charged IDRs and form RNA-dependent condensates in vitro. Together, these observations suggest that charged IDRs and their multivalent interactions with RNA may provide a more general mechanism for nucleolar enrichment among DDXs.

The sequence-conserved segment adjacent to the positively charged region may contribute to a more selective level of specificity during ribosome biogenesis. Our findings suggest that one potential contribution of this segment is to support the structural organization of an Rpl3-binding interface. However, only a small subset of the conserved residues within this segment is predicted to contact Rpl3 directly, suggesting that its functional contribution may extend beyond Rpl3 recognition. Mutations targeting the predicted Dbp9–Rpl3 interface impair pre-rRNA processing and 60S subunit production, accompanied by reduced association with Rpl3. Even though a direct interaction remains to be established, this functional connection is consistent with previous genetic links between Dbp9, Dbp6, Dbp7 and Rpl3 during early 60S maturation (Rosado et al, 2006; Daugeron et al, 2001; Aquino et al, 2021). Interestingly, mutations in the corresponding interface of human DDX56 also reduced RPL3 association, supporting evolutionary conservation.

Focusing on the predicted Dbp9–Rpl3 interaction interface, the altered interactome of Dbp9^5xAla^ provides further insight into the stage of ribosome assembly at which Dbp9 may act. The preferential association of Dbp9^WT^ with Rpl3, Ssf1, Rrp15 and Mak11 is consistent with early pre-60S intermediates around the stage of stable Rpl3 incorporation and stabilization of rRNA domain VI (Kater et al, 2017; Sanghai et al, 2018). Structural comparisons further suggest that the predicted Dbp9-binding surface on Rpl3 is accessible in these early intermediates but becomes occluded by YBL028C during subsequent maturation (Fig EV7B), potentially restricting Dbp9 association to a defined stage of early pre-60S assembly (Kater et al, 2017; Sanghai et al, 2018). Dbp9 could facilitate efficient Rpl3 incorporation, as described for Dbp7 (Aquino et al, 2021), contribute to subsequent remodeling events involving the Ssf1 module, as proposed for Dbp10 (Mitterer et al, 2023; Cruz et al, 2024), or a combination of both. Whether Dbp9’s function is ATPase-dependent, structural, or both, as described for Has1 (Dembowski et al, 2013; Gnanasundram et al, 2019), remains to be determined.

Together, our findings support a model in which the C-terminal IDR of Dbp9 provides two complementary levels of specificity that are both essential for Dbp9 function and yeast growth: the positively charged segment promotes Dbp9 enrichment and retention within the nucleolus, whereas the adjacent sequence-conserved segment likely supports more selective interactions with pre-ribosomal particles. The predicted Dbp9–Rpl3 interaction interface provides a concrete example of how the conserved segment may contribute to this second level of specificity. More broadly, our findings illustrate how distinct segments within a single IDR can direct a DEAD-box ATPase to both its cellular compartment and its molecular site of action.

## Materials and Methods

### Generation of yeast strains

Yeast strains and plasmids generated in this study (see Table S1 and S2) were produced by standard molecular cloning procedures. All plasmids were completely sequenced before usage. All yeast strains were derived from the Saccharomyces cerevisiae BY4742 background (MATα his3Δ1 leu2Δ0 lys2Δ0 ura3Δ0). Unless otherwise indicated, yeast cells were grown at 30 °C in YPD medium. Scarless genomic integration of OsTIR1, MAK11-mNeonGreen, NOP56-ymTurquoise2 and mAID-V5-DBP9 was performed by CRISPR-Cas9 mediated genome editing based on the pML104 system (Laughery et al, 2015). Suitable single guide RNA (sgRNA) target sequences were identified using the webtool CHOPCHOP version 2 (Labun et al, 2019). Target-specific sgRNA constructs were generated by stitch PCR using pML104 as template and construct-specific primers (Table S2). Repair templates containing the desired genomic modification and flanking homology regions were likewise generated by stitch PCR using the respective primers. For genome editing, approximately 600 ng of sgRNA construct, 1 µg of repair template, and 150 ng of SwaI-linearized pML104 were co-transformed into yeast cells. Transformants were selected on synthetic complete medium lacking uracil (SC−Ura) and screened by colony PCR. Positive clones were subsequently streaked for single colonies on medium containing 5-fluoroorotic acid (5-FOA) to counter select the URA3-containing Cas9 plasmid, consistent with the design of the pML104 system (Laughery et al, 2015). Inducible overexpression constructs were integrated at the his3Δ1 locus. For this purpose, 2 µg of the respective integration plasmid was linearized with SwaI and the complete digestion reaction was used for yeast transformation. Transformants were selected on synthetic complete medium lacking histidine (SC−His). All generated strains were initially screened by colony PCR. Correct genomic integration was further verified by PCR amplification of the modified genomic locus followed by sequencing of the resulting PCR product. Primers used for strain construction are listed in Table S4.

### Yeast growth assays in 96-well plates

Single yeast colonies were picked from agar plates and used to inoculate overnight cultures in YPD medium. The following day, overnight cultures were diluted to an OD₆₀₀ of 0.2 in 5 ml YPD and incubated at 30 °C with orbital shaking at 200 rpm for 3–4 h, until cultures reached an OD₆₀₀ of 0.5–0.8. Cultures were then diluted to an OD₆₀₀ of 0.2 in 3 ml YPD in 15 ml Falcon tubes. To ensure identical starting densities, cultures were mixed thoroughly by vortexing, the OD₆₀₀ was measured again, and cultures were further diluted to an OD₆₀₀ of 0.1 in a final volume of 2 ml. For each condition, 750 µl of culture was combined with 750 µl of YPD containing either DMSO (1:500) or Ethanol (1:1000) or 5-Ph-IAA and ß-estradiol, resulting in the final concentrations indicated in the respective experiments. For growth measurements, 200 µl of each culture were transferred into the wells of a sterile flat-bottom 96-well plate (Falcon, Cat# 353075), with three technical replicates per strain and condition. The remaining 900 µl of each culture were incubated for 3 h at 30 °C in a thermoshaker (Thermomixer C, Eppendorf) at 1000 rpm. Cells were then pelleted by centrifugation for 1 min at 8000 × g and used for Western blot analysis. Growth assays were performed at 30 °C using a SPECTROstar Nano plate reader (BMG LABTECH). OD₆₀₀ was measured every 10 min. Prior to each measurement, plates were subjected to orbital shaking at 300 rpm for 8 min followed by linear shaking at 300 rpm for 2 min. Doubling times were calculated from the initial exponential growth phase using log-transformed OD₆₀₀ values between 0.1 and 0.8 and within the time range of 2-15h. A linear regression fit with an R² > 0.96 was used to determine the growth rate, and the doubling time was calculated as: Td = ln(2) / slope. All growth assays were performed with biological replicates, corresponding to independent cultures started from different single colonies on three separate days. Each biological replicate included three technical replicates per strain and condition.

### NADH-coupled ATPase assay

ATPase activity was measured using an NADH-coupled ATP regeneration assay in a 384-well plate format. Two master mixes were prepared for each condition. Master mix 1 contained 10 µM purified protein, 30 mM HEPES-KOH pH 7.5, 100 mM NaCl, 2 mM MgCl₂, 1 mg/ml BSA, 20% glycerol, and twice the desired final concentration of the respective RNA or DNA. Master mix 2 contained 30 mM HEPES-KOH pH 7.5, 100 mM NaCl, 2 mM MgCl₂, 5 mM ATP, 20 mM DTT, 2.4 mM NADH, 12 mM phosphoenolpyruvate, and 22 U/ml pyruvate kinase/lactate dehydrogenase. Master mix 2 was incubated for 30–60 min at room temperature before use. For each reaction, 12 µl of master mix 1 were transferred into a 384-well plate. The reaction was initiated by the addition of 12 µl of master mix 2, followed by mixing in the well. NADH consumption was monitored by measuring the decrease in absorbance at 340 nm using a Spark multimode microplate reader (Tecan) over 90–120 min. The decrease in NADH concentration over time was used to calculate the rate of ATP consumption, assuming a 1:1 stoichiometry between NADH oxidation and ATP hydrolysis in the coupled assay. The resulting ATP consumption rate was expressed as ATP hydrolyzed per second. To obtain the protein-normalized ATPase activity, this rate was divided by the final protein concentration in the reaction, yielding the ATP hydrolysis rate per protein molecule per second. Each assay condition was measured on three independent days, with three technical replicates performed per condition on each day.

### Protein expression and purification

Recombinant proteins were expressed in E. coli LOBSTR transformed with pETMCN-based expression plasmids under the respective antibiotic selection. For protein expression, overnight cultures grown in LB medium supplemented with 1% (w/v) glucose and the appropriate antibiotics were diluted into 1 L Terrific Broth (TB) medium to a starting OD₆₀₀ of 0.05 and grown at 37 °C and 120 rpm for approximately 3 h until reaching an OD₆₀₀ of 0.6–0.8. Cultures were subsequently transferred to 4 °C and allowed to cool for 1–2 h. Protein expression was induced by addition of IPTG to a final concentration of 250 µM, followed by incubation overnight at 20 °C and 120 rpm. Cells were harvested by centrifugation at 5,000 × g for 15 min at 4 °C. Cell pellets were snap-frozen in liquid nitrogen and stored at −80 °C until further processing.

For each 1 L expression culture, cell pellets were resuspended in approximately 50 mL lysis buffer (50 mM potassium phosphate, pH 8.0, 1 M NaCl, 10% (w/v) glycerol) supplemented with protease inhibitors, DNase I, and 0.1 mg/mL RNase A. Cells were lysed by high-pressure homogenization using an EmulsiFlex-C5 homogenizer (Avestin). Cell lysates were cleared by centrifugation at 45,000 × g for 1 h at 4 °C, followed by filtration through a 0.45 µm filter. Imidazole was subsequently added to the cleared lysate to a final concentration of 50 mM. His₁₀-tagged proteins were purified using an ÄKTA pure chromatography system by immobilized metal affinity chromatography (IMAC) using self-packed 5 mL Ni-NTA Sepharose columns. Following sample application, columns were washed with 5 column volumes (CV) of lysis buffer. To remove bound nucleic acids, columns were subsequently washed with 30 mL lysis buffer supplemented with 10 mM ATP, 20 mM MgCl₂, and 0.1 mg/mL RNase A and DNase I. Columns were then washed with an additional 10 CV of lysis buffer containing 75 mM imidazole. Bound proteins were eluted with lysis buffer containing 300 mM imidazole. Eluted protein fractions were diluted fourfold with imidazole-free lysis buffer to reduce the imidazole concentration to 75 mM and incubated overnight with 3C protease to cleave the His₁₀-MBP affinity tag.

Cleaved affinity tags, uncleaved protein, and His-tagged 3C protease were removed by reverse IMAC. Proteins were subsequently purified by size-exclusion chromatography (SEC) using a HiLoad 16/600 Superdex 200 pg, HiLoad 26/600 Superdex 200 pg, or HiLoad 16/600 Superdex 75 pg column (Cytiva), depending on the molecular weight of the respective protein. SEC was performed in lysis buffer supplemented with 2 mM MgCl₂ and 3 mM β-mercaptoethanol.

Protein-containing fractions from the initial IMAC, reverse IMAC, and SEC, as well as the final pooled protein fractions, were analyzed by sodium dodecyl sulfate-polyacrylamide gel electrophoresis (SDS-PAGE) under reducing conditions followed by Coomassie staining.

Clean SEC fractions corresponding to monomeric protein were concentrated using Amicon Ultra centrifugal filters (Merck) with an appropriate molecular-weight cutoff (MWCO) up to 300-500 µM protein concentration. Protein concentrations were determined from the absorbance at 280 nm measured using a NanoDrop One spectrophotometer (Thermo Scientific), based on the molecular weight and calculated molar extinction coefficient (ε₂₈₀) of the respective protein. Concentrated proteins were aliquoted, snap-frozen in liquid nitrogen, and stored at −80 °C until further use. Protein integrity and purity of the final preparations were assessed by SDS-PAGE using 200 ng total protein per lane.

### Chemical labeling of proteins

Chemical labeling was performed as previously described (Dörner et al, 2025; Garbelyanski et al, 2026). Untagged recombinant proteins were chemically labeled with ATTO488 NHS-ester dye (ATTO-TEC GmbH, Cat# AD-488-31). To favor N-terminal labeling, proteins were incubated with ATTO 488 NHS ester at a protein-to-dye molar ratio of 1:4 for 1 h at pH 6.5 at room temperature in the dark. Proteins and ATTO NHS-ester dyes were mixed at a molar ratio of 1:4, followed by 1 h incubation at room temperature, protected from light. Using Zeba™ Spin Desalting Columns (Thermo Fisher Scientific), free dye was removed and the labelled protein was exchanged into storage buffer (50mM Tris-HCl pH 7.5, 1 M NaCl, 10% glycerol (w/v), 2 mM MgCl_2_ and 3 mM β-mercaptoethanol). Finally, all NHS-labelled proteins were concentrated using Amicon Ultra-4 centrifugal filters (Merck Millipore) to 50–100µM into storage buffer and snap-frozen in liquid nitrogen and stored at −80°C.

### In vitro condensation assay

Condensation assays were performed as previously described (Dörner et al, 2025; Garbelyanski et al, 2026). Condensation assays were carried out in 384-well, black, optically clear, flat-bottom, ultra-low-attachment-coated PhenoPlates (Revvity, Cat# 6057800). Protein stocks were diluted in protein storage buffer to a concentration of 10x of the final assay concentration. For visualization of untagged protein variants, ATTO-labeled protein was spiked into the 10× protein stocks at a final labeling fraction of 1%. The 10× protein stocks were transferred to individual wells and mixed with assay master mix at a ratio of 1:10 to yield the final assay conditions: 5 µM of recombinant Dbp9 variants (or as indicated, a dilution series from 5 to 1 µM) in reaction buffer containing 50 mM HEPES (pH 7.0), 50 or 100 mM NaCl, 2 mM ATP, 0.5 µg/µL BSA, and, where indicated, 50 ng/µL polyU RNA (Sigma, Cat# P9528-25MG). In the condensation assay using S-V5 constructs, a final concentration of 10 µM of each construct was used in reaction buffer containing 50 mM MES (pH 6.0), 50 mM NaCl, 6.5% PEG, 2 mM ATP, 0.5 µg/µL BSA, and 50 ng/µL polyU RNA.

After reaction assembly, the plate was centrifuged at 100×g for 30 seconds, and incubated at 25°C on the stage of the temperature-controlled microscope prior imaging. The time between reaction assembly and imaging was timed and controlled for each well, resulting in a constant total incubation time for each reaction of 30 minutes, to allow for direct comparison. Images were acquired on a temperature-controlled, inverted Nikon Ti2 wide field microscope equipped with a ×40 Plan Apo Lambda air objective NA 0.95, a Lumencor SPECTRA light source and a Hamamatsu ORCA-Fusion cMOS camera (Hamamatsu, Cat# C14440-20UP). All conditions were imaged using Differential Interference Contrast (DIC) microscopy and the appropriate fluorescence channels. Four images were acquired in each well. Each experiment was done in 3 independent replicates with new protein and buffer dilutions. Microscope operation and acquisition were controlled using Nikon NIS-Elements software with automated acquisition via the JOBS module. Illumination intensity and exposure times were optimized for each fluorescent label and kept constant within the experiment. Images were processed by adjusting brightness and contrast using the open microscopy environment (OMERO). For each panel, representative images are shown.

### Droplet quantification

Condensation assays were quantified as previously described (Garbelyanski et al, 2026). Images were analyzed using Nikon NIS-Elements GA3 software (Nikon) with the integrated Segment.ai module. A representative subset of images from different LLPS experiments was used to train the AI-based segmentation model to identify droplets based on the raw GFP (488 nm) signal. The trained model was subsequently applied to all images to automatically segment droplets. Droplets touching the image borders were excluded from further analysis. Detected droplets were quantified for droplet number, droplet area and mean fluorescence intensity. Droplet density was calculated for each field of view by dividing the number of detected droplets by the imaged area and is reported as droplets/mm². Samples containing fewer than 10 segmented droplets were excluded from the downstream analysis. This threshold was applied as a quality-control measure to ensure that segmented objects represented bona fide phase-separated droplets detected by the segmentation algorithm. Measurements from individual fields of view were first averaged within each biological replicate. Three independent biological replicates were analyzed, and data are presented as the mean ± SD across biological replicates, with individual biological-replicate means shown as separate data points. For plotting purposes, the images containing no detected droplets were assigned a droplet density of 0 droplets/mm², a droplet size of 0, and a maximum droplet fluorescence intensity of 0. Data processing, filtering, and plotting were performed in R (RStudio) using custom scripts available upon request.

### Automated Imaging of Yeast Cells in 384-Well plates

Yeast strains were grown overnight in YPD medium at 30 °C. Overnight cultures were diluted to an OD₆₀₀ of 0.2 and grown for 3–4 h at 30 °C until reaching an OD₆₀₀ of 0.5–0.8. For imaging experiments, a culture volume corresponding to 1 mL at an OD₆₀₀ of 0.1 was transferred to a 2 mL reaction tube and cells were collected by centrifugation at 11,000 × g for 3 min. Cell pellets were resuspended in 1 mL YPD medium supplemented with or without β-estradiol. If not otherwise indicated 100 nM estradiol was used. Cultures were incubated for 3 h at 30 °C and 1,000 rpm in a thermomixer.

Following treatment, cells were collected by centrifugation, the supernatant was removed, and cells were washed once with 1 mL synthetic complete dextrose (SCD) medium supplemented with the respective β-estradiol concentration. Cells were subsequently resuspended in 1 mL of the same medium. For imaging, 5 µL of the cell suspension was transferred into an uncoated 384-well plate and mixed with 15 µL SCD medium containing the respective β-estradiol concentration. Cells were sedimented at the bottom of the plate by centrifugation at 100 × g for 1 min prior to imaging. The rest of the culture was used for TCA extraction and Western Blotting to verify the expression of the respective proteins.

Cells were imaged using an inverted Nikon Ti2 widefield fluorescence microscope equipped with a Nikon CFI Plan Apochromat DM Lambda 100× oil-immersion objective (NA 1.45, working distance 0.13 mm) and an ORCA-Fusion digital CMOS camera (Hamamatsu, Cat# C14440-20UP), controlled by NIS-Elements software. Automated acquisition was performed using a Nikon JOBS imaging pipeline, sequentially imaging all wells and acquiring four fields of view per well.

For mScarlet fluorescence, images were acquired with an exposure time of 500 ms at 40% LED power. mNeonGreen fluorescence was acquired with an exposure time of 500 ms at 40% LED power, and mTurquoise fluorescence with an exposure time of 250 ms at 40% LED power.

### TCA protein extraction and Western blotting

For whole-cell protein extraction, yeast cell pellets were resuspended in 200 µL water and supplemented with 50 µL 1.875 M NaOH. Samples were vortexed and incubated on ice for 5 min. Proteins were precipitated by addition of 50 µL 100% (w/v) trichloroacetic acid (TCA). Samples were vortexed and incubated on ice for at least 10 min, followed by centrifugation at 20,000 × g for 10 min at 4 °C. The supernatant was discarded and the protein pellet was resuspended in the desired amount of 1× SDS loading buffer. The pellet was resuspended in 25 µl and 10 µl were used for Western blot analysis. Proteins were separated on NuPAGE 4–12% Bis-Tris Mini Protein Gels (1.0 mm; Thermo Fisher Scientific) at 120 V for 69 min. Proteins were subsequently transferred onto PVDF membranes by semi-dry blotting using a Power Blotter system (Thermo Fisher Scientific). Membranes were blocked for at least 30 min in 5% (w/v) milk powder dissolved in 1× phosphate-buffered saline (PBS). Primary antibodies (mouse monoclonal anti-V5, GeneTex, Cat# GTX635260; anti-Pgk1, Abcam, Cat# ab113687; and anti-Rpl3, DSHB, Cat# ScRPL3) were typically diluted 1:1,000 in antibody dilution buffer (1× PBS, 1% [w/v] bovine serum albumin [BSA], 0.05% [w/v] sodium azide) and incubated with the membranes overnight. Following primary antibody incubation, membranes were washed three times with approximately 25 mL washing buffer (1× PBS, 0.05% [v/v] Tween-20). The HRP-conjugated goat anti-mouse IgG secondary antibody (Sigma-Aldrich, Cat# A0168) was diluted 1:20,000 and incubated with the membranes for 45 min. Following secondary antibody incubation, membranes were washed extensively with washing buffer, including at least five buffer exchanges and an extended wash of at least 15 min with gentle agitation. Chemiluminescent signals were developed using Immobilon Western chemiluminescent HRP substrate (Millipore) and detected using a Fusion FX imaging system (Vilber).

### Immunoprecipitation of ymScarlet-V5 tagged proteins

For immunoprecipitation followed by mass spectrometry (IP-MS), four independent cultures originating from individual yeast colonies were analyzed for each condition. Overnight cultures were diluted to an OD₆₀₀ of 0.1 in 15 mL YPD medium and grown for 2 h at 30 °C. Cultures were subsequently diluted 1:1 with 15 mL YPD containing 400 nM β-estradiol, resulting in a final β-estradiol concentration of 200 nM and a total culture volume of 30 mL. Cells were grown for an additional 4 h and harvested by centrifugation for 10 min at 4,500 rpm. Cell pellets were washed once with 1× PBS.

Cell pellets were resuspended in ice-cold lysis buffer containing 50 mM Tris-HCl, pH 8.0, 150 mM NaCl, 2 mM MgCl₂, 0.5% (v/v) NP-40, 1 mM DTT, 20 mM β-glycerophosphate, 0.4 mM PMSF, 10 µM bestatin, 2 µM E64, 1 µM pepstatin A, 10 µM 1,10-phenanthroline, and 1 µM phosphoramidon. The volume of lysis buffer was adjusted to the amount of harvested biomass, using 2 mL lysis buffer per 30 OD₆₀₀ units, with a minimum resuspension volume of 600 µL. For mechanical cell disruption, 600 µL cell suspension was combined with 600 µL glass beads in 2 mL screw-cap tubes. Cells were disrupted using a FastPrep-24 5G homogenizer (MP Biomedicals) for three cycles of 45 s at 6 m/s. Lysis was performed in a cold room, with 1 min cooling intervals between cycles to minimize sample heating.

Following mechanical lysis, the supernatant was recovered and supplemented with 200 µL lysis buffer containing Benzonase to end up at 125 U per sample. Samples were subsequently sonicated using a Bioruptor at 4 °C for 20 cycles of 30 s sonication followed by 30 s recovery. Lysates were maintained on ice following sonication and cleared by centrifugation at 12,000 × g for 10 min at 4 °C. The resulting supernatants were recovered, and protein concentrations were estimated based on absorbance measurements using a NanoDrop spectrophotometer (Thermo Scientific). Lysate volumes were adjusted with lysis buffer to obtain approximately comparable amounts of total protein for each immunoprecipitation, with a final sample volume of 1.5 mL.

Prior to immunoprecipitation, a 15 µL aliquot of each lysate was collected as input sample and supplemented with 5 µL 4× SDS loading buffer. For each immunoprecipitation, lysates were combined with 30 µL RFP-Trap Magnetic Agarose bead slurry (ChromoTek), previously equilibrated by washing twice with lysis buffer. Samples were incubated with the beads overnight at 4 °C with continuous mixing. Following incubation, a 15 µL aliquot of the unbound fraction was collected and supplemented with 5 µL 4× SDS loading buffer.

For washing, beads were transferred to low-protein-binding tubes and washed three times with wash buffer 1 (50 mM Tris-HCl, pH 8.0, 150 mM NaCl, 1 mM EDTA, 0.5% [v/v] NP-40, and 1 mM DTT). Beads were subsequently transferred to fresh low-protein-binding tubes and washed three times with wash buffer 2 (50 mM Tris-HCl, pH 8.0, 150 mM NaCl, and 1 mM EDTA). Following the final wash, beads were transferred to fresh tubes.

For mass spectrometry analysis, bound proteins were eluted in 40 µL elution buffer containing 5% (w/v) SDS, 100 mM triethylammonium bicarbonate (TEAB), and 10 mM tris(2-carboxyethyl)phosphine (TCEP). Samples were incubated at 95 °C for 5–10 min, and eluates were recovered into fresh 1.5 mL tubes and processed for mass spectrometry as described below. For Western blot analysis, bound proteins were eluted directly from the beads by boiling for 10 min in 40 µL 1× SDS sample buffer.

### MS sample preparation

Following immunoprecipitation and elution, protein samples were heated at 95 °C for 10 min and subsequently alkylated with 20 mM iodoacetamide for 30 min at 25 °C in the dark. Proteins were then processed using S-Trap Micro Spin Columns (ProtiFi, Cat# C002-MICRO). The entire IP eluate (40 μL) was acidified with phosphoric acid to a final concentration of approximately 1.2% (v/v) and mixed with six volumes of S-Trap binding buffer (90% [v/v] methanol, 100 mM triethylammonium bicarbonate [TEAB], pH 7). Samples were loaded onto S-Trap micro columns and centrifuged at 4,000 × g for 1 min. Columns were washed three times with 150 μL S-Trap binding buffer before being transferred to fresh collection tubes. For on-column digestion, 20 μL digestion buffer (50 mM TEAB, pH 8) containing 1 μg trypsin (Pierce, Thermo Fisher Scientific) was added to each column, followed by incubation at 47 °C for 1 h. Peptides were sequentially eluted by centrifugation at 4,000 × g for 1 min using 40 μL digestion buffer, 40 μL 0.2% (v/v) formic acid, and 35 μL 50% (v/v) acetonitrile containing 0.2% (v/v) formic acid. Combined peptide eluates were dried by vacuum centrifugation and either directly analyzed or stored at −20 °C until further use.

### LC–MS/MS acquisition and data analysis

Dried peptides were resuspended in 0.1% (v/v) aqueous formic acid, and 0.1 μg of peptides per sample was subjected to liquid chromatography–tandem mass spectrometry (LC–MS/MS) using an Orbitrap Exploris 480 mass spectrometer coupled to an EASY-nLC 1200 system (both Thermo Fisher Scientific). Peptides were separated on a reversed-phase HPLC column (75 μm × 30 cm) packed with ReproSil-Pur Saphir C18 resin (1.5 μm; Dr. Maisch GmbH), maintained at 60 °C, at a flow rate of 0.2 μL/min. Separation was performed using buffer A (0.1% [v/v] formic acid in water) and buffer B (80% [v/v] acetonitrile, 0.1% [v/v] formic acid in water), with a gradient increasing from 2% to 8% B over 5 min, 8% to 25% B over 25 min, and 25% to 35% B over 10 min.

Mass spectrometric data were acquired in data-independent acquisition (DIA) mode with a cycle time of 3 s. MS1 spectra were acquired in centroid mode at a resolution of 60,000 FWHM at m/z 200, covering an m/z range of 350–910, with a normalized automatic gain control (AGC) target of 300% and a maximum ion injection time of 50 ms. MS2 spectra were acquired in centroid mode at a resolution of 15,000 FWHM at m/z 200, covering a precursor m/z range of 400–900 using quadrupole isolation windows of 12 m/z with no overlap. The first mass was set to m/z 120, with a normalized AGC target of 3000% and a maximum injection time of 22 ms. Precursor ions were fragmented by higher-energy collisional dissociation (HCD) at a normalized collision energy of 28%, with one microscan acquired per spectrum. Raw mass spectrometry data were processed using Spectronaut (v21, standard settings, Biognosys, Schlieren) against a Saccharomyces cerevisiae protein sequence database (downloaded on 13 April 2023 from uniprot.org, 6744 sequences). For ribosomal proteins with A and B paralogs, only the sequence of the A paralog was retained and assigned a combined A/B identifier. The database was further supplemented with the FASTA sequences of OsTIR1, Mak11, Nop56 and Scarlet tags, as well as 393 common contaminants. Database searching was performed with full tryptic specificity, allowing three missed cleavages. Carbamidomethylation of cysteine residues was specified as a fixed modification, while methionine oxidation and protein N-terminal acetylation were included as variable modifications.

Quantitative proteomics data were further analyzed using ProteoFlux (v1.10.5, https://github.com/Afanc/proteoflux, DOI: 10.5281/zenodo.18640998). Precursor intensities were filtered using run-level posterior error probability (PEP) and q-value thresholds of ≤ 0.01. Low-intensity signals were treated as left-censored measurements using a threshold of 5000. Precursor intensities were aggregated to peptide-level quantities and subsequently summarized to protein abundances using directlfq, followed by median-based sample normalization by tag (Scarlet–V5 tag) to account for differences in bait recovery between samples. Differential protein enrichment was assessed using linear models with empirical Bayes moderation using limma. For affinity purification–mass spectrometry (AP–MS) analysis, protein abundances were compared between Scarlet control, Dbp9WT and Dbp9⁵ˣᴬˡᵃ samples across four biological replicates. Protein abundances were normalized to the Scarlet–V5 tag to account for differences in bait recovery between samples. Differential protein enrichment was assessed using moderated t-test statistics with Benjamini–Hochberg correction for multiple testing and visualized using volcano plots displaying log₂-transformed fold changes against −log₁₀-transformed adjusted p-values. We further required a minimum of two precursors per protein to be identified and quantified in all replicates of at least one condition.

### RNA-binding analysis by fluorescence anisotropy

RNA binding was analyzed by fluorescence anisotropy using a 6-FAM-labeled 18-uridine RNA oligonucleotide (18U RNA). Final assay conditions were 50 mM potassium phosphate, pH 6.8, 100 mM NaCl, 2 mM MgCl₂, 1 mM DTT, 1% (v/v) 1,6-hexanediol, 2.5% (v/v) glycerol, and 12.5 nM 6-FAM-labeled 18U RNA.

Purified proteins stored in 50 mM potassium phosphate, pH 7.5, 1 M NaCl, 2 mM MgCl₂, 3 mM β-mercaptoethanol, and 10% (v/v) glycerol were adjusted to the assay conditions prior to the binding experiment. Protein samples were first diluted 2.5-fold with NaCl-free buffer to reduce the NaCl concentration to 400 mM. The resulting protein solution was subsequently diluted 1:1 with buffer containing 50 mM potassium phosphate, 2 mM MgCl₂, 2 mM DTT, and 4% (v/v) 1,6-hexanediol. Following this adjustment, proteins were present in 50 mM potassium phosphate, 200 mM NaCl, 2 mM MgCl₂, 1 mM DTT, 5% (v/v) glycerol, and 2% (v/v) 1,6-hexanediol, with residual β-mercaptoethanol originating from the protein storage buffer. Protein samples were centrifuged for 5 min at maximum speed at 4 °C prior to preparation of the dilution series.

A 16-step twofold serial dilution of each protein was prepared using matching dilution buffer to maintain constant buffer composition throughout the titration. Protein concentrations were verified spectrophotometrically using a NanoDrop instrument.

For fluorescence anisotropy measurements, 6 µL RNA master mix was first dispensed into each well, followed by 6 µL of the respective protein dilution, resulting in a final assay volume of 12 µL. The RNA master mix was prepared at twofold concentration such that the final assay contained 50 mM potassium phosphate, pH 6.8, 2 mM MgCl₂, 1 mM DTT, and 12.5 nM 6-FAM-labeled 18U RNA after addition of the protein sample. Each protein concentration was measured in technical triplicate.

Following sample preparation, plates were incubated in the dark for 40–60 min. Fluorescence anisotropy was subsequently measured using a Spark multimode microplate reader (Tecan) for 10 consecutive measurement cycles per well (excitation filter: 480/20 nm, emission filter: 535/25).

Fluorescence anisotropy values were averaged across the 10 measurement cycles for each well. Binding curves were fitted by nonlinear regression using a quadratic binding model accounting for ligand depletion (one-site binding with finite ligand concentration) in GraphPad Prism 10:

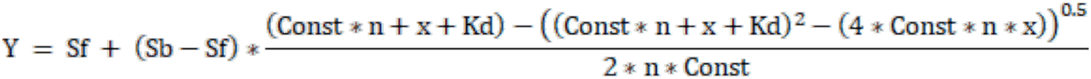

where (Y) represents the measured fluorescence anisotropy, Sf and Sb the anisotropy of free and bound RNA, respectively, Const the total RNA concentration (12.5 nM), x corresponding protein concentration, Kd the apparent dissociation constant, and n the binding stoichiometry parameter (set to 1 here).

### Sequence alignment and charge analysis

Protein sequences of Dbp9/DDX56 orthologues from *Saccharomyces cerevisiae* (UniProt: Q06218), *Candida albicans* (Q5A4P9), *Schizosaccharomyces pombe* (O60080), *Arabidopsis thaliana* (Q9SW44), *Drosophila melanogaster* (Q9VRI0), *Xenopus laevis* (B1WAT1), *Mus musculus* (Q9D0R4) and *Homo sapiens* (Q9NY93-1) were aligned using MAFFT with the L-INS-i algorithm. Corresponding conserved and positively charged C-terminal regions were defined based on the conservation of the S. cerevisiae Dbp9 sequence and the respective positions in the multiple sequence alignment.

The apparent net charge at pH 7 was estimated from the amino acid composition using the Henderson–Hasselbalch equation and standard side-chain pKa values (Asp, 3.9; Glu, 4.1; His, 6.0; Cys, 8.3; Tyr, 10.1; Lys, 10.5; Arg, 12.5). N- and C-terminal charges were included for calculations of full-length proteins, whereas only side-chain contributions were considered for internal sequence regions. Charge per residue was calculated by dividing the apparent net charge by the number of amino acids in the respective sequence or region. Calculations were performed in R using custom scripts available upon request.

### Sample preparation for Northern blotting and Polysome profiling

For Northern blot and polysome profiling experiments, yeast cultures were inoculated from a single colony and grown overnight in 15 mL YPD medium at 30 °C. The following day, cultures were diluted to an OD₆₀₀ of 0.2 in 70 mL YPD medium and grown for 3–4 h at 30 °C and 200 rpm. Cultures were subsequently adjusted to an OD₆₀₀ of 0.4 and split into 40 mL aliquots for the different treatment conditions. Three treatment conditions were analyzed: an untreated control containing the corresponding ethanol and DMSO vehicle controls, depletion of endogenous Dbp9 by addition of 5-Ph-IAA (auxin), and combined induction and depletion, in which expression of the respective estradiol-inducible Dbp9 construct was induced prior to depletion of endogenous Dbp9.

For the depletion condition, cells were treated with 50 µM auxin for 1 h before sample collection. For the combined induction and depletion condition, cells were first treated with 100 nM β-estradiol for 1 h, followed by addition of 50 µM auxin and incubation for an additional 1 h. Untreated control samples were collected in parallel. Cells were subsequently harvested and processed either for RNA extraction and Northern blot analysis or for polysome profiling as described.

### Polysome profiling

Following treatment as described above, the OD₆₀₀ of each culture was measured and a culture volume corresponding to 25 mL at an OD₆₀₀ of 0.6 was collected. Cycloheximide (CHX) (BioChemica, Cat# A0879) was added to a final concentration of 0.1 mg/mL, and cultures were incubated for 3 min with rotation. Cells were harvested by centrifugation at 4,500 × g for 5 min at 4 °C, washed once with 25 mL ice-cold, sterile-filtered 1× PBS, and centrifuged again under the same conditions. Cell pellets were snap-frozen and stored at −20 °C until further processing.

For polysome extraction, cell pellets were resuspended in 500 µL freshly prepared lysis buffer containing 10 mM Tris-HCl, pH 7.5, 100 mM NaCl, 30 mM MgCl₂, 0.2 mg/mL heparin, 0.1 mg/mL CHX, PMSF (BioChemica, Cat# A0999), and protease inhibitor cocktail (Thermo Fisher Scientific), and 1/10 volume of RNase inhibitor (Recombinant RNasin, Promega, Cat# N2515). Acid-washed glass beads were added, and cells were lysed by vigorous agitation for 15 min at 4 °C. To recover the lysate from the glass beads, two holes were introduced into the bottom of each screw-cap tube using a 20-gauge needle. The perforated tube was placed into a fresh collection tube containing 5 µL PMSF, and the lysate was collected by centrifugation at 500 × g for 2 min at 4 °C. The recovered lysate was centrifuged at 8,000 × g for 2 min at 4 °C, and the supernatant was transferred to a fresh tube and clarified by an additional centrifugation at 8,000 × g for 10 min at 4 °C. The resulting supernatant was carefully recovered without disturbing the pellet.

Linear 5–50% (w/v) sucrose gradients were prepared in gradient buffer containing 50 mM Tris-HCl, pH 7.5, 50 mM NH₄Cl, 12 mM MgCl₂, and CHX. Gradients were prepared in SW41 ultracentrifugation tubes using a Gradient Master 108 (BioComp) and equilibrated for at least 2 h or overnight at 4 °C.

RNA concentrations of the clarified lysates were determined by nanodrop, and an amount of lysate corresponding to 200 µg total RNA was loaded onto each sucrose gradient. Samples were separated by ultracentrifugation at 36,000 rpm for 2.5 h at 4 °C using a Discovery 90SE ultracentrifuge (Sorvall) equipped with a TH-641 rotor. Following centrifugation, gradients were fractionated using a piston gradient fractionator (PGF, BioComp) equipped with a Triax flow cell (BioComp) while continuously monitoring absorbance to generate ribosome profiles. Profiles were recorded and exported for subsequent analysis.

### Polysome profile analysis

Polysome profiles were analyzed using custom code developed with assistance from ChatGPT (OpenAI). For each profile, the positions of the free ribosomal fraction, 40S, 60S, 80S, and polysome peaks, as well as the corresponding integration boundaries, were defined manually by visual inspection. To correct for the background signal, a linear baseline was defined manually by selecting two reference points within the profile valleys. The baseline was calculated as the straight line connecting these two points and subtracted from the complete absorbance profile according to: Y_corrected = Y − [y₁ + ((y₂ − y₁)/(x₂ − x₁)) × (x − x₁)] where Y is the measured absorbance, Y_corrected is the baseline-corrected absorbance, and (x₁, y₁) and (x₂, y₂) denote the two manually selected baseline reference points. Peak areas corresponding to the free ribosomal fraction, 40S, 60S, 80S, and polysomes were quantified from the baseline-corrected profiles using trapezoidal numerical integration. For quantitative analyses, ribosomal subunit abundance was assessed by calculating the 40S/60S ratio.

For graphical representation only, each baseline-corrected profile was normalized by dividing the absorbance values by the total integrated area of the profile, extending from the peak of the free fraction to the last polysome peak. This resulted in a total integrated area of 1 for each profile, thereby accounting for differences in sample loading and facilitating comparison between profiles. This normalization was applied exclusively for visualization and did not affect the calculated 40S/60S ratios or any statistical analyses.

All peak positions, integration boundaries, baseline corrections, and integrated regions were visually inspected before final acceptance of the analysis.

### Total yeast RNA extraction for Northern blot analysis

Frozen yeast cell pellets were thawed and resuspended in 600 µL ice-cold lysis buffer composed (50 mM Tris-HCl, pH 8.0, 150 mM NaCl, 1% [v/v] NP-40, 0.5% [w/v] sodium deoxycholate, 0.1% [w/v] SDS, and 2 mM DTT) supplemented with 1/10 volume of RNase inhibitor (Recombinant RNasin, Promega, Cat# N2515). Cell suspensions were transferred to 2 mL screw-cap tubes containing 100 µL acid-washed glass beads and lysed using a FastPrep homogenizer at 6.5 m/s for 45 s per cycle. Lysis was performed in 5 cycles at 4 °C, with 5 min cooling intervals between cycles.

Large cell debris was removed by two consecutive centrifugation steps at 1,300 × g for 5 min at 4 °C. The supernatants were transferred to fresh tubes, adjusted to a final volume of 600 µL with lysis buffer, and supplemented with sodium acetate to a final concentration of 0.3 M. Subsequently, 800 µL preheated acidic phenol (ROTH, Cat# X985.1) was added, and samples were incubated at 65 °C for 5 min at 900 rpm in a thermomixer, then 5 min on ice. Following incubation, 2 µL glycogen (Roche, Cat# 10901393001, 20mg/ml) and 200 µL chloroform were added. Samples were vortexed thoroughly and centrifuged at 10,000 rpm for 5 min at room temperature to separate the aqueous and organic phases. The aqueous phase was recovered and extracted once more with an equal volume of phenol (circa 400 µl), followed by an additional extraction with an equal volume of chloroform (circa 300 µl). RNA was precipitated by supplementing the recovered aqueous phase with 2 µL glycogen, sodium acetate to a final concentration of approximately 0.3 M, and 2.5 volumes of ethanol 100%. Samples were mixed thoroughly and stored at −80 °C for at least 1 h. RNA was subsequently recovered by centrifugation at 18 000 g for 20 min at 4 °C. The RNA pellet was washed twice with 500 µL 70% ethanol (5 min centrifugation) and resuspended in 20 µL nuclease-free water.

### Northern blot analysis

For Northern blot analysis, purified total RNA was diluted to 2 µg/µL. 3ul of RNA samples were mixed 1:1 with glyoxal loading solution and incubated for 1 h at 50 °C for denaturation. RNA ladders were treated with an equal volume of glyoxal loading solution under the same conditions. Samples corresponding to 6 µg total RNA were separated by agarose gel electrophoresis using gels prepared in freshly prepared 10 mM phosphate buffer. Electrophoresis was performed at 70 V for approximately 5 h with continuous circulation of the running buffer. RNA was visualized by ethidium bromide staining, and gels were imaged prior to transfer using an E-Box Gel Documentation System (Vilber).

Following electrophoresis, gels were equilibrated in 10X saline-sodium citrate (SSC) buffer for 5 min. RNA was transferred overnight by capillary transfer in 10× SSC onto positively charged Hybond-N+ nylon membranes (Cytiva, Cat# RPN203B). Following transfer, membranes were washed for 5 min in 2× SSC and RNA was immobilized by two consecutive rounds of UV crosslinking using a Stratagene UV Stratalinker 2400. Membranes were rinsed with ultrapure water and stained with 0.02% (w/v) methylene blue in 0.3 M sodium acetate, pH 5.2, to visualize transferred RNA. Following imaging, membranes were completely destained in 0.2× SSC containing 1% (w/v) SDS and kept hydrated until hybridization.

For radioactive probe preparation, 10 pmol DNA oligonucleotide (see Table S3, (Aquino et al, 2021)) was diluted in water and heated at 70 °C for 3 min, followed by cooling on ice for 1 min. Oligonucleotides were 5′-end labeled using T4 polynucleotide kinase (NEB, Cat# M0236L) in the supplied PNK buffer and 25 µCi [γ-³²P]ATP. Labeling reactions were incubated at 37 °C for 30 min. Labeled probes were subsequently purified using G-50 MicroSpin columns (Cytiva, Cat# 27533001) to remove unincorporated nucleotides.

For hybridization, membranes were incubated in 15 mL ROTI Hybri-Quick hybridization buffer (Roth, Cat# A981.1) supplemented with 100 µg/mL salmon sperm DNA (Invitrogen, Cat# 15632011V) for 30 min at 42 °C. Purified radiolabeled probes were subsequently added directly to the hybridization buffer, and membranes were incubated overnight at 42 °C. Following hybridization, membranes were washed three times for 20 min in 2× SSC containing 0.1% (w/v) SDS. Radioactive signals were detected by phosphorimaging (Amersham Typhoon IP from Cytiva) and used for quantitative analysis.

### Northern blot quantification and statistical analysis

Northern blot signals were quantified by densitometric analysis using ImageJ. Baselines were manually drawn beneath individual peaks in the lane intensity profiles, and peak areas were measured. Pre-rRNA signals were normalized to the corresponding mature 18S rRNA signal visualized by methylene blue staining. For graphical representation, values were further normalized to the mean control value of the respective strain and pre-rRNA species. Data are presented as mean ± SD from three independent biological replicates. Statistical analyses were performed in R using one-way repeated-measures ANOVA on log-transformed, 18S-normalized values, followed by Dunnett-adjusted comparisons against the corresponding control. Statistical analyses were performed separately for each strain and pre-rRNA species.

### Protein–protein interaction prediction using AlphaFold-Multimer

Protein–protein interactions were screened using AlphaFold-Multimer v2.3. Multiple sequence alignments were generated on CPUs, while structural predictions were performed on A100 GPUs. Five models were generated for each protein pair. In Saccharomyces cerevisiae, Dbp9 and Rpl3 were individually screened against a set of 525 proteins associated with ribosome biogenesis and the nucleolus, identified using AmiGO 2. In humans, DDX56 and RPL3 were individually screened against a set of 1,026 proteins. For each predicted complex, interaction confidence metrics were calculated and extracted, including the maximum interface predicted template modeling score (ipTM), the maximum combined confidence score (0.8 × ipTM + 0.2 × pTM), and the maximum predicted DockQ2 score (pDockQ2) across the five predicted models. Predicted complexes were considered high-confidence interaction candidates if they met either of the following criteria: a maximum ipTM score ≥ 0.8 or a maximum pDockQ2 score ≥ 0.23. Candidates meeting either criterion were subsequently subjected to manual inspection. The models were analyzed and plotted using Jupyter notebooks. Predicted structural models and predicted aligned error (PAE) plots were visualized, and figures were prepared using UCSF ChimeraX (v1.12).

### Analysis of charge properties and sequence conservation

Charge distributions and sequence conservation profiles were calculated and visualized using custom code developed with assistance from ChatGPT (OpenAI).

Full-length orthologous protein sequences of individual DEAD-box ATPases were aligned to the corresponding S. cerevisiae protein sequence using the Needleman–Wunsch global alignment algorithm (Needleman and Wunsch, 1970), with a match score of +2, a mismatch score of −1, and a linear gap penalty of −2. Pairwise alignments were merged into a common reference-anchored alignment, with insertions relative to the S. cerevisiae sequence left-aligned at the respective insertion sites.

Net charge per residue (NCPR) was calculated for each protein sequence using a sliding window of 11 residues. Lysine and arginine were assigned a charge of +1, aspartate and glutamate a charge of −1, and all remaining amino acids a charge of 0. NCPR was calculated as the difference between the number of positively and negatively charged residues divided by the total number of residues within each window. The resulting NCPR values were subsequently mapped onto the combined alignment.

Amino acid sequence conservation was assessed using the BLOSUM62 substitution matrix (Henikoff and Henikoff, 1992) and expressed as the percentage of aligned residue pairs with a positive substitution score within a sliding window of 11 pairwise alignment positions. Positions containing a gap in one sequence were counted as nonmatches, whereas positions containing gaps in both sequences were excluded from the calculation. Per-residue pLDDT scores of the corresponding S. cerevisiae proteins were obtained from the AlphaFold Protein Structure Database and plotted alongside the charge and sequence conservation profiles.

### Analysis of IDR charge composition and predicted self-interactions

The fraction of charged residues (FCR) and Mean-field self-interaction parameters (ε) were calculated and visualized using custom code developed with assistance from ChatGPT (OpenAI). The FCR of individual IDRs of S. cerevisiae DEAD-box ATPases was calculated as the sum of positively (lysine and arginine) and negatively (aspartate and glutamate) charged residues divided by the total number of residues within the respective IDR. Mean-field self-interaction parameters (ε) were calculated using a browser implementation of the FINCHES Python package (https://finches.readthedocs.io/en/latest/epsilon.html), providing the sequence of each IDR as both input sequences. Negative and positive ε values indicate predicted net attractive and repulsive intermolecular interactions, respectively.

### Transfection and immunofluorescence

50,000 cells HeLaK (Hela Kyoto) were seeded on 12 wells containing one coverslip and transfected the next day by incubating 50 µl OptiMEM with 300 ng DNA and 2 µl Fugene HD (Promega, E2312) for 15 min at RT before adding it to the cells. 24 h post-transfection, cells were washed 3x with PBS, fixed 15 min in 3% PFA in PBS, washed 3x with PBS, permeabilized 10 min in 0.1% Triton X-100 in PBS, washed 3x with PBS, blocked 30 min in 1% BSA in PBS (PBS/BSA), stained 2 h in anti-HA tag (Abcam, ab20084) and anti-nucleophosmin (Abcam, ab10530), both 1:500 in PBS/BSA, washed 3x with PBS, incubated 30 min in A488 anti-rabbit (Thermo Scientific, A21206) and A568 anti-mouse (Thermo Scientific, A10037), both 1:300 in PBS/BSA, washed 3x with PBS, stained 10 min in 2.5µg/ml DAPI (Roth, 6843), washed 3x with PBS, mounted on Vectashield (Vector Labs, 303231) and sealed with nail polish.

### Fluorescence microscopy and image acquisition

Fluorescence images of fixed HeLaK cells expressing HA-tagged DDX56^WT^ or the indicated mutants were acquired using a Nikon Ti2 inverted microscope equipped with a Perfect Focus System (PFS), a Crest X-Light V3 spinning-disk confocal system, a Lumencor CELESTA seven-channel light source, a CFI Plan Apo Lambda D 60×/1.42 NA oil-immersion objective and a Teledyne Photometrics Kinetix sCMOS camera. Images were manually acquired using NIS-Elements AR (Nikon, version 5.42.07), with four fields of view acquired per experimental condition per biological replicate. Z-stacks comprising 15 optical sections with a z-step of 0.4 µm and a lateral pixel size of 0.108 µm were acquired for each field of view. The following excitation wavelengths and emission filters were used: DAPI, 405 nm (FF01-432/36); GFP, 470 nm (FF01-515/30); and Cy3, 545 nm (FF01-595/31). All channels were acquired with an exposure time of 300 ms and a relative laser power setting of 90%. Identical acquisition settings were maintained across experimental conditions and biological replicates. Maximum intensity projections (MIPs) were generated from the acquired z-stacks and used for subsequent image segmentation and quantitative analysis. No deconvolution was applied.

### Image analysis and quantification of DDX56 nucleolar partitioning

Image segmentation and feature extraction were performed on maximum intensity projections using a custom pipeline implemented in the General Analysis 3 (GA3) module of NIS-Elements AR (Nikon, version 6.10.02). Nuclei were segmented by intensity thresholding of the DAPI signal. In the absence of a cytoplasmic marker, estimated whole-cell masks were generated by expanding the nuclear masks by 10 µm while preventing overlap between neighboring masks and maintaining separation between individual cells. The expansion distance was selected to encompass the majority of the cytoplasmic region. These masks were used to define the estimated cytoplasmic regions for quality control.

Nucleoli were segmented based on the NPM1 signal using the AI-based object segmentation tool (Segment Objects.ai) implemented in NIS-Elements. The model was trained over three iterative training cycles using three randomly selected images representing different experimental conditions, each containing approximately 50 or more cells. Nucleoli were manually annotated using the software-assisted object detection tool. The same trained segmentation model was subsequently applied to all images across experimental conditions and biological replicates.

Object areas and integrated DDX56 fluorescence intensities were extracted and further processed using custom Python scripts. For cells containing multiple nucleoli, nucleolar areas and integrated fluorescence intensities were summed to obtain an area-weighted mean nucleolar fluorescence intensity per cell. The mean fluorescence intensity of the nucleoplasm was calculated by subtracting the total nucleolar integrated fluorescence intensity and pixel count from the corresponding measurements of the entire nuclear region, as follows:

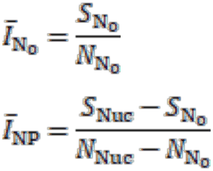

where SNuc and SNo denote the integrated fluorescence intensities of the entire nuclear region and all nucleoli within a given cell, respectively, and NNuc and NNo denote their corresponding pixel counts, obtained by dividing object areas by the pixel area (inferred from the exported whole-cell area, integrated intensity and mean intensity measurements). The nucleolar partition coefficient (PC) was calculated at the single-cell level as the ratio of mean DDX56 fluorescence intensity within nucleoli to that within the nucleoplasm (the nuclear region excluding nucleoli):

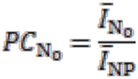

The common quality-control criteria required positive and finite nucleolar, nucleoplasmic and estimated cytoplasmic areas and integrated fluorescence intensities, as well as positive and finite whole-cell mean fluorescence intensity. Nucleolar partition coefficients were log₂-transformed at the single-cell level and subsequently averaged within each experimental condition and biological replicate. The GA3 analysis pipeline and trained segmentation model are available from the corresponding author upon reasonable request.

### Statistical analysis

Statistical comparisons between DDX56 WT and each mutant were performed using two-sided paired Student’s t-tests on replicate-level means from four independent biological replicates, with Holm–Bonferroni correction across the 16 comparisons in the original partitioning analysis (four mutants and four partition coefficient comparisons). Biological replicates were considered the independent statistical units. Data are presented as mean ± standard deviation (SD), with individual biological replicate means indicated.

### Co-transfection and pull-down of HA-Strep-Strep-tagged DDX56

HeLaK cells were seeded at a density of 250,000 cells per 10 cm dish and transfected 24 h later. For each 10 cm dish, 3 µg of the RPL3–V5 plasmid (pMH3001) was combined with 3 µg of a plasmid encoding the tag alone (HA-Strep-Strep), HA-Strep-Strep-DDX56 or the HA-Strep-Strep-DDX56^4xAla^ variant (pMH2058, pMH2892 or pMH2917 respectively). DNA and 24 µL of PEI (1 mg/mL) were incubated in 600 µL of Opti-MEM for 15 min at room temperature before addition to the cells. The medium was replaced 24 h after transfection. At 48 h post-transfection, cells were washed with 1× PBS, harvested by scraping in 1× PBS and snap-frozen.

For each pull-down, the equivalent of cells from 1.5 10 cm dishes was resuspended in 1.5 mL of lysis buffer (50 mM Tris-HCl, pH 7.5, 75 mM NaCl, 20 mM β-glycerophosphate, 10 mM NaF, 2 mM MgCl₂, 1 mM DTT and 0.1% Triton X-100). Cells were mechanically disrupted by 20 strokes using a Dounce homogenizer. Lysates were supplemented with 125 U of Benzonase per sample and incubated on ice for 1 h. Following Benzonase treatment, the NaCl concentration was adjusted to a final concentration of 250 mM. Lysates were subsequently clarified by centrifugation at 20,000 × g for 5 min. The resulting supernatants were incubated with approximately 25 µL of Strep-Tactin®XT beads per sample for 1.5 h at 4 °C with continuous rotation. Following incubation, beads were washed five times with 1 ml (50 mM tris/HCl pH 7.5, 250 mM NaCl, 1mM EDTA, 1mM DTT), and bound proteins were eluted by boiling in 1× SDS sample buffer. Eluates were subsequently analyzed by Western blotting.

## Data availability

Imaging data will be deposited in the BioImage Archive (EMBL-EBI). All mass spectrometry proteomics data associated with this manuscript will be deposited to the ProteomeXchange consortium via MassIVE (https://massive.ucsd.edu). Any additional information required to reanalyze the data reported in this paper is available from the lead contact upon request.

## Author contributions

Conceptualization, F.W., C.d.A. and M.H.;

Methodology, F.W., and C.d.A.;

Formal analysis, F.W., C.d.A., D.O. and G.B.;

Investigation, F.W., C.d.A., D.O., G.B. and N.B.;

Resources, F.W., and C.d.A.;

Visualization, C.d.A., F.W., D.O., and G.B.;

Funding acquisition, M.H.;

Supervision, M.H.;

Writing - original draft, C.d.A., F.W. and M.H.;

Writing - reviewing & editing, D.O.;

## Acknowledgements

We are grateful to the Biozentrum Proteomics Core Facility, especially Alexander Schmidt and Ulrike Lanner, for support in setting up, performing, and analyzing the proteomics experiments. We thank Timothy Sharpe and Tobias Mühlethaler from the Biozentrum Biophysics Facility for assistance with biophysical characterization assays and for valuable discussions. We thank Debdatto Mookherjee for introducing us to polysome profiling and the Zavolan lab, in particular Nitish Mittal, for providing access to their polysome profiling equipment and for their technical assistance. We thank Stephanie Heinrich for her guidance on yeast handling and imaging, Vikram Panse for plasmids for expression of ribosomal proteins, and Anne Spang and Ulrike Kutay for their valuable feedback and insightful discussions throughout the project. We further thank Sebastian Abegg, Daniel Grygorowicz and Julia Andrist for their contributions to experimental and computational work. We thank the entire Hondele laboratory for stimulating discussions, ideas, and continuous support throughout this project. We also thank Michelle Gut, Kerstin Dörner, and Matej Siketanc for critically reading the manuscript and providing valuable feedback. M.H. acknowledges support from the Swiss National Science Foundation (PCEFP3_187052) and the European Research Council (ERC-ST2020 950262). M.H. received institutional funds from the Kanton Basel-Stadt and Basel-Land provided to the Biozentrum of the University of Basel. D.O. acknowledges financial support from the “Fellowships for Excellence” from the International PhD Program in Molecular Life Sciences of the Biozentrum, University of Basel.

## Disclosure of AI use

Code for polysome profile analysis, comparative protein sequence analysis, charge distribution analysis and FINCHES-based characterization of intrinsically disordered regions was developed with assistance from ChatGPT (OpenAI). The analytical procedures and resulting outputs were reviewed and verified by the authors. ChatGPT (OpenAI) was additionally used during manuscript preparation to assist with language editing, sentence restructuring and improving the clarity and concision of scientific writing. All AI-assisted text was critically reviewed and edited by the authors, who take full responsibility for the final manuscript. Study design, generation of primary experimental data, interpretation of results and formulation of scientific conclusions were performed by the authors. All analyses, interpretations and final manuscript content were reviewed and approved by the authors.

## Supplemental Information

Supplemental Figures: Expanded View figures EV1 – EV8:

Supplemental Tables 1-4

Supplemental Table 1: Yeast strains used in this study

Supplemental Table 2: Plasmids used in this study

Supplemental Table 3: Northern Blot probes used in this study

Supplemental Table 4: Oligonucleotides used for strain generation

Supplemental Table 5: AlphaFold scores; yeast dataset

Supplemental Table 6: AlphaFold scores; human dataset

Supplemental Table 7: Quantitative mass spectrometry analysis of Dbp9 immunoprecipitates

