## Supplementary material for "The C-terminal region of Dbp9 promotes nucleolar localization and pre-60S particle engagement": SupplmentalFigures

### Supplemental Figures and Figure legends

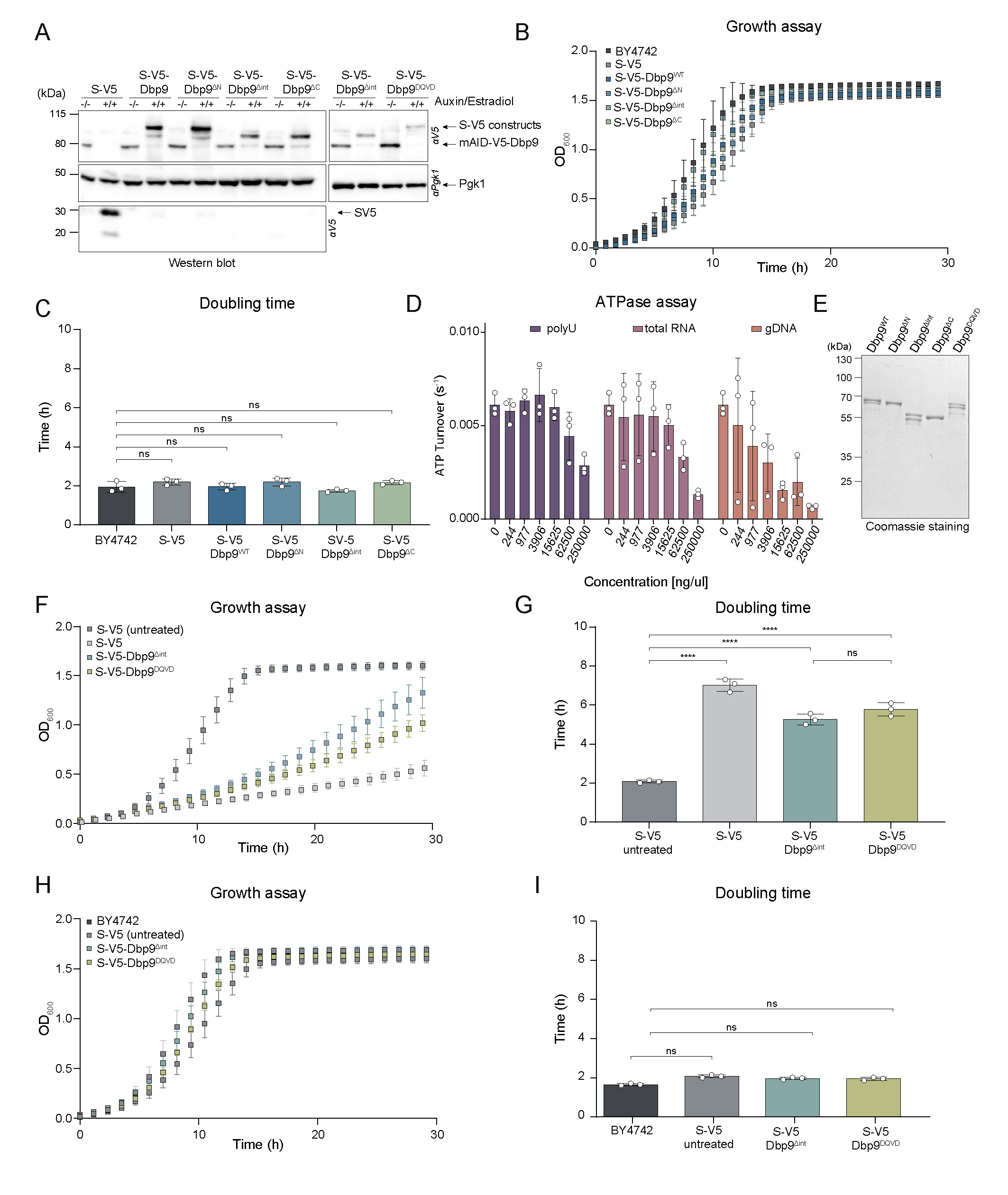

#### Figure EV1

#### Figure EV1

(A) Representative Western blots showing depletion of endogenous Dbp9 and expression of the S-V5-Dbp9 rescue constructs used in the growth experiments in Fig 1D and Fig EV1C or Fig EV1F-I. (B) Growth curves at 30 °C of the yeast strains used in Fig 1D and the parental strain BY4742 under untreated conditions (n = 3).
(C) Corresponding doubling times calculated from the growth curves in B (n = 3).
(D) In vitro ATPase activity of Dbp9^WT^ in the presence of increasing concentrations of poly(U) RNA, yeast total RNA or yeast genomic DNA (gDNA). ATP turnover rates are expressed in s⁻¹. Bars represent mean ± SD, with individual replicates shown as dots
(E) Representative Coomassie-stained SDS–PAGE gels of purified proteins (200 ng per lane) used in Fig 1F, EV1D and EV3A.
(F) Growth curves at 30 °C of yeast strains expressing the indicated Scarlet-V5 constructs following depletion of endogenous Dbp9 (n = 3). A strain expressing Scarlet-V5 alone was included under induced (S-V5) and untreated (S-V5 untreated) conditions. Growth curves of strains under untreated conditions are shown in H.
(G) Corresponding doubling times calculated from growth curves in F (n = 3).
(H) Growth curves at 30 °C of the yeast strains used in F and the parental strain BY4742 under untreated conditions (n = 3).
(I) Corresponding doubling times calculated from growth curves in H (n = 3).
Data information: In (C, G, I), statistical significance was determined by one-way ANOVA followed by Tukey's multiple-comparisons test (****, P < 0.0001; ns, not significant). Bars represent mean ± SD, with individual replicates shown as dots.

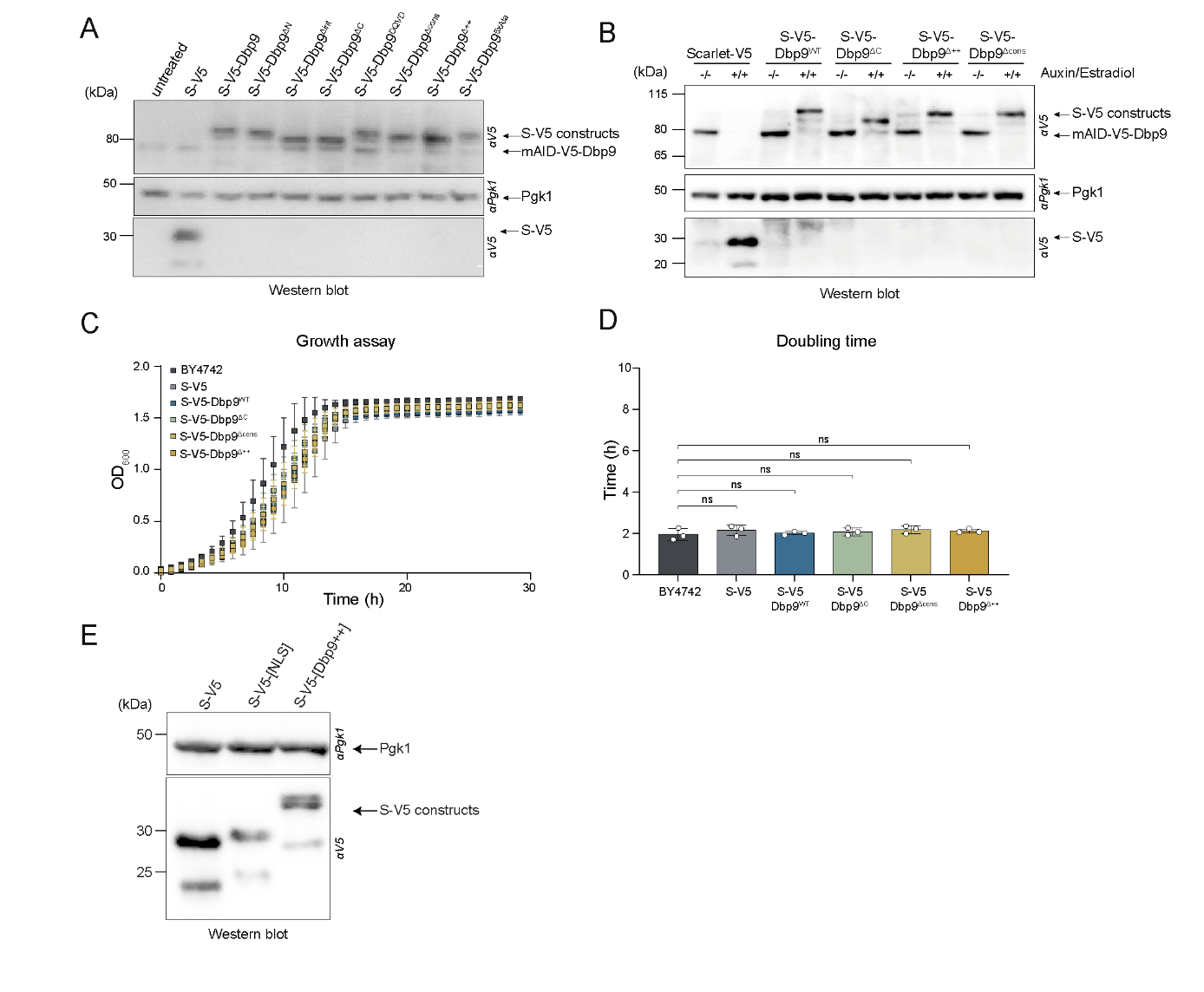

#### Figure EV2

(A) Representative Western blots showing expression of the Scarlet-V5 constructs used for fluorescence microscopy in Fig 2A
(B) Representative Western blot showing depletion of endogenous Dbp9 and expression of the Scarlet-V5 rescue constructs used in the growth assay in Fig 2C.
(C) Growth curves at 30 °C of the yeast strains used in Fig 2C and the parental strain BY4742 under untreated conditions (n = 3).
(D) Corresponding doubling times calculated from C (n = 3). Statistical significance was determined by one-way ANOVA followed by Tukey's multiple comparisons test (ns, not significant). Bars represent mean ± SD, with individual replicates shown as dots.
(E) Representative Western blot showing depletion of endogenous Dbp9 and expression of the Scarlet-V5 rescue constructs used in Fig 2E.

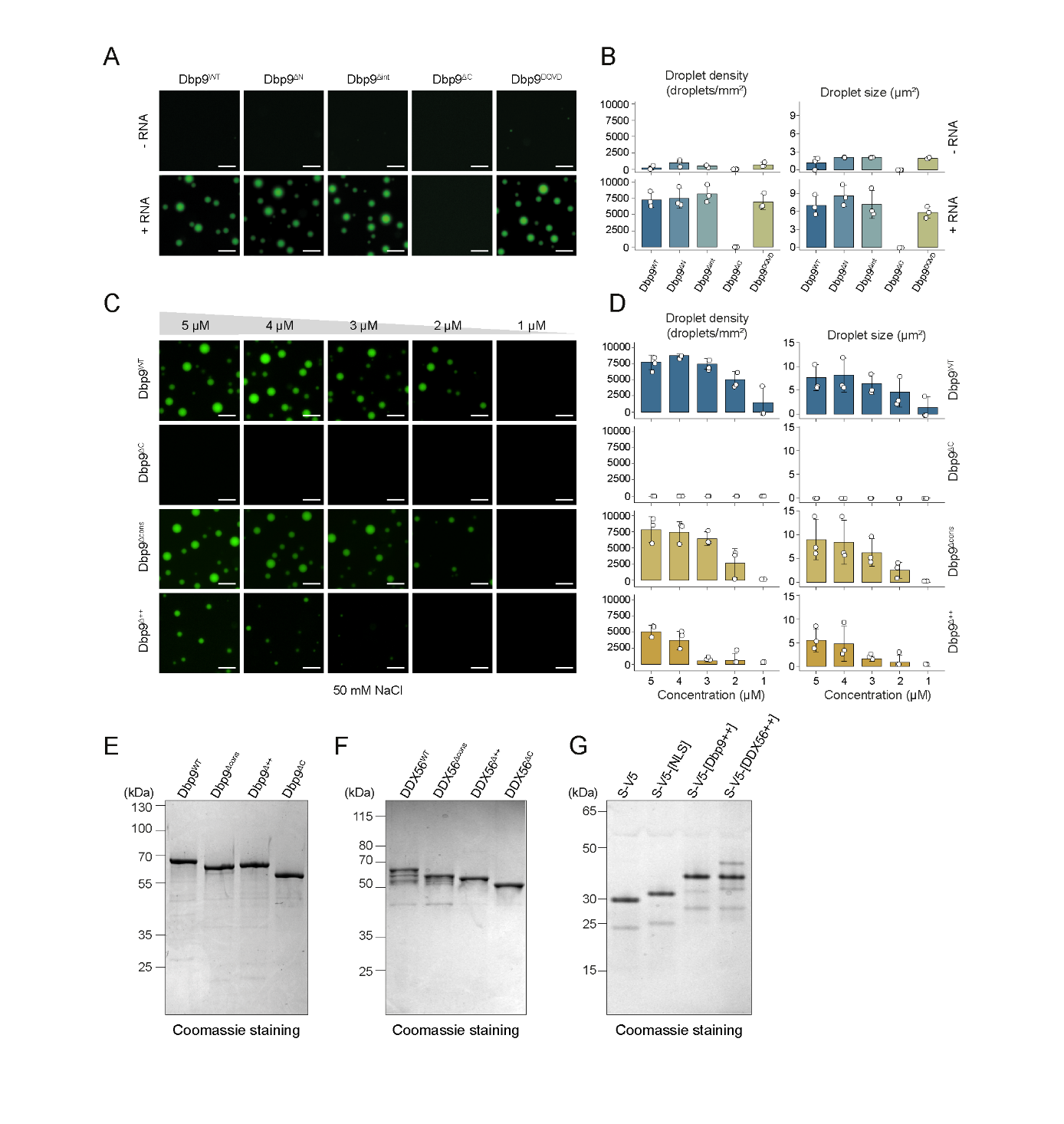

#### Figure EV3

#### Figure EV3

(A) Fluorescence microscopy images of in vitro condensation assays of the indicated protein variants in the presence or absence of poly(U) RNA.
(B) Quantification of droplet density and size for Dbp9 variants shown in A.
(C) Fluorescence microscopy images of in vitro condensation assays of the indicated protein variants as in Fig 3A, but at 50mM NaCl.
(D) Quantification of droplet density and size for Dbp9 variants shown in C.
(E-G) Representative Coomassie-stained SDS–PAGE gels of purified proteins (200 ng per lane) used in the indicated experiments. E: Fig 3A, Fig 3G and Fig EV3C, F: Fig 3C, G: Fig 3E.

Data information: In (A, C), condensation assays were performed with 5 µM of protein and at 50mM NaCl. Images are representative of three independent experiments. Scale bars, 10 µm.
In (B, D), droplet density is expressed as droplets/mm² and droplet area in µm². Data represent mean ± SD with individual replicate means shown as dots (n=3).

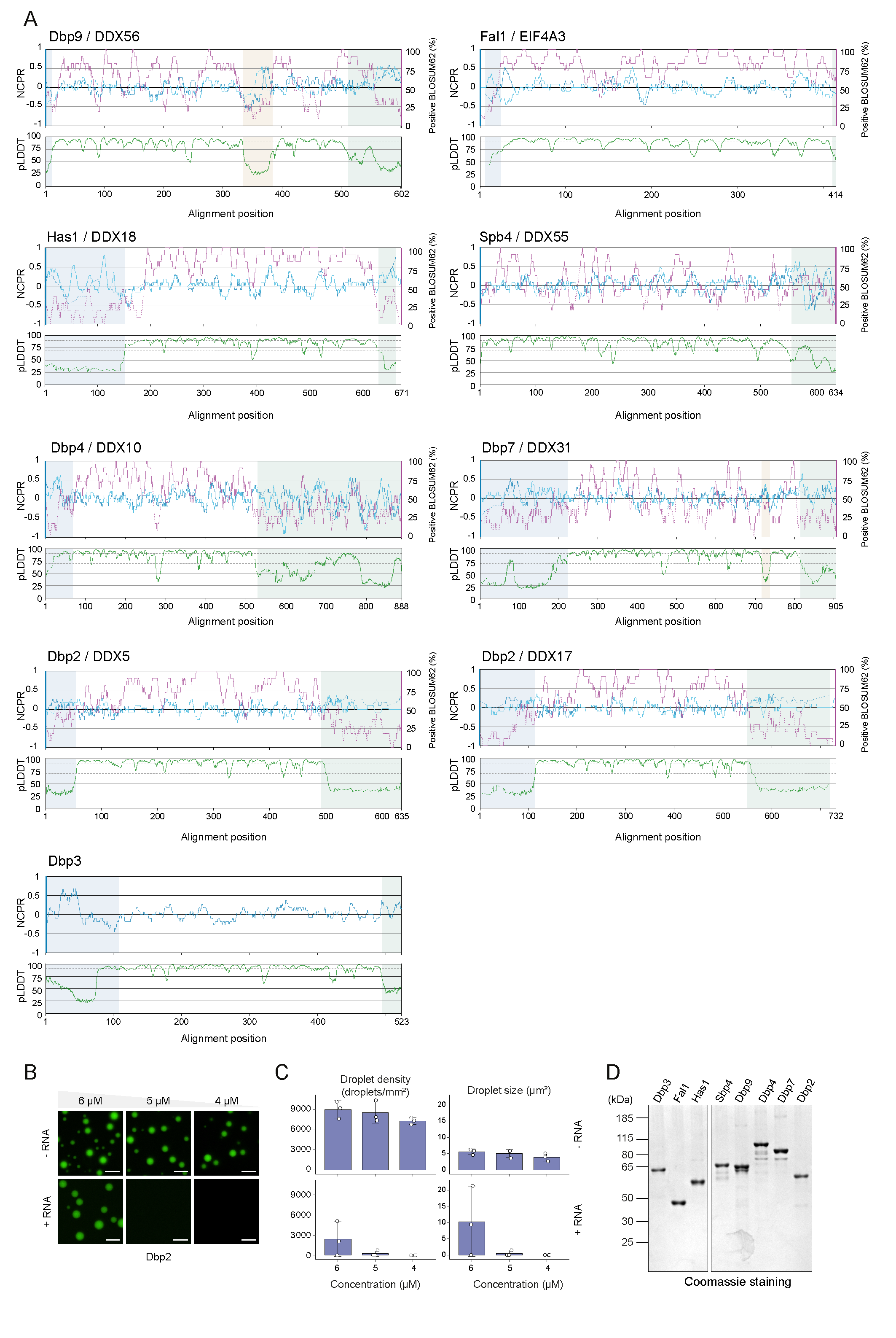

#### Figure EV4

#### Figure EV4

(A) Net charge per residue (NCPR, left y-axis) and amino acid sequence conservation (percentage of aligned residue pairs with a positive BLOSUM62 substitution score, right y-axis) of orthologous human DDXs aligned to their respective yeast protein sequences (Dbp3 was not assigned to any orthologue). The blue, beige and green boxes highlight the N-terminal, internal, and C-terminal IDRs, respectively. NCPR and sequence conservation were calculated using sliding windows of 11 residues and 11 pairwise alignment positions, respectively. The lower panels show the per-residue pLDDT scores of the corresponding yeast proteins obtained from AlphaFold-predicted structures. Dotted lines indicate gaps in the sequence alignment.
(B) Fluorescence microscopy images of in vitro condensation assays with purified Dbp2 in the absence and presence of poly(U) RNA, at pH 7.0 and 100 mM NaCl. 6 to 4 µM of protein were used, with 1% ATTO488-labeled protein added to each reaction. Images are representative of three independent experiments. Scale bars, 10 µm. Coomassie-stained SDS–PAGE gels of purified Dbp2 are shown in D.
(C) Quantification of droplet density and size for Dbp2 shown in B. Droplet density is plotted as droplets/mm² and droplet area in µm². Data represent mean ± SD, with individual replicate means shown as dots (n=3).
(D) Representative Coomassie-stained SDS–PAGE gels of purified proteins (200 ng per lane) used in Fig 4B and EV4B.

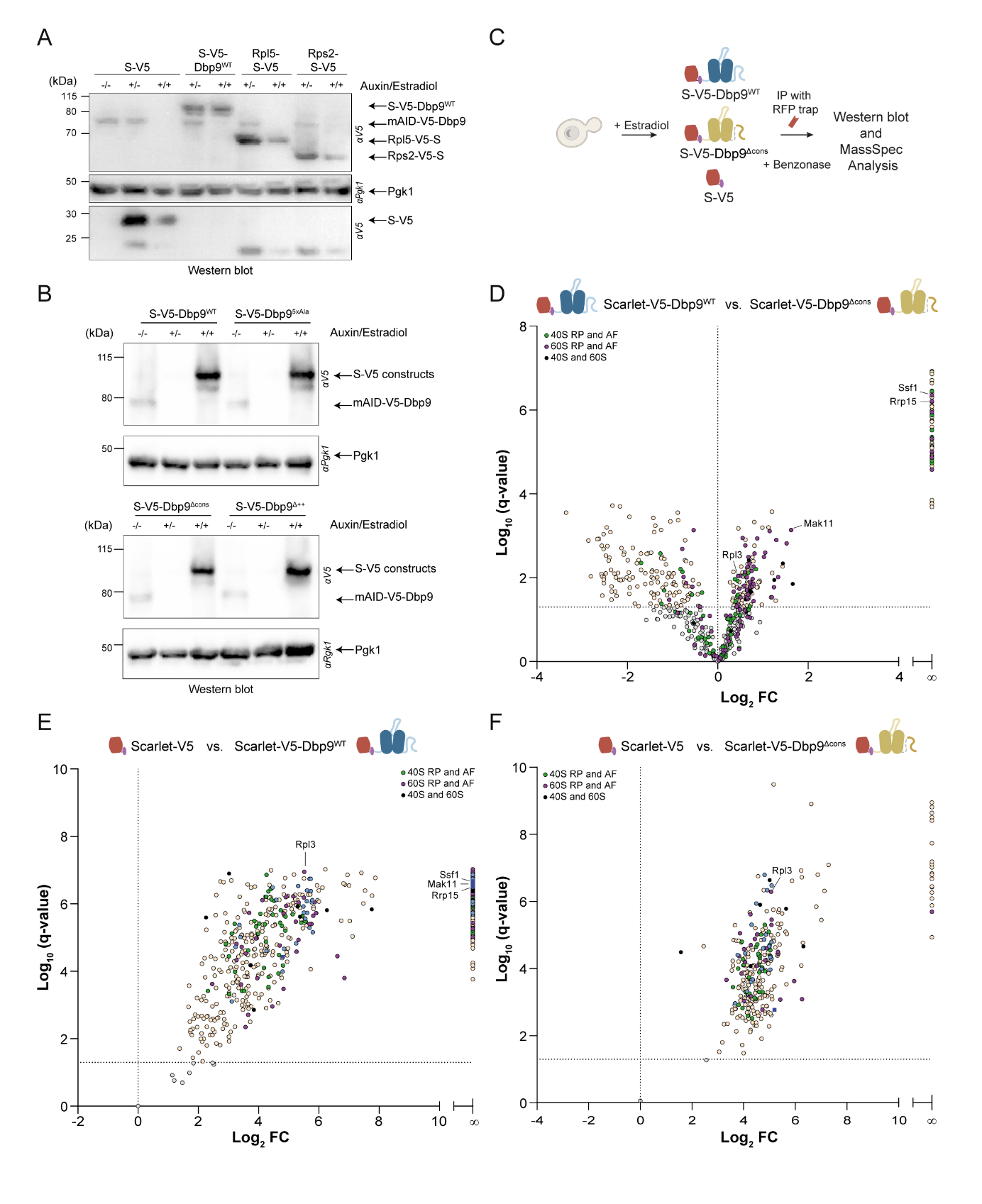

#### Figure EV5

#### Figure EV5

(A) Representative Western blot showing depletion of endogenous Dbp9 and expression of the Scarlet-V5-tagged ribosomal proteins used for fluorescence microscopy in Fig 5A.
(B) Representative Western blot showing depletion of endogenous Dbp9 and expression of the Scarlet-V5-tagged Dbp9 variants used for Northern Blot analysis and polysome profiling in Fig 5B and 5D, respectively.
(C) Schematic of the immunoprecipitation workflow. Scarlet-V5, Scarlet-V5-Dbp9WT and Scarlet-V5-Dbp9Δcons were expressed in yeast following estradiol induction. Cell lysates were treated with Benzonase, and proteins were immunoprecipitated using magnetic RFP-Trap beads for Western blotting (Fig 6F) and mass spectrometry (EV5D-F).
(D) Volcano plot comparing proteins co-immunoprecipitated with Scarlet-V5-Dbp9WT and Scarlet-V5-Dbp9Δcons, analyzed by mass spectrometry (n = 3 independent biological replicates). The x-axis shows the log₂ fold change (WT/Δcons), and the y-axis shows −log₁₀(q-value). The horizontal dotted line indicates the significance threshold (q = 0.05). Selected early pre-60S assembly factors are highlighted.
(E-F) Volcano plots as in D, comparing proteins co-immunoprecipitated with Scarlet-V5-Dbp9WT (E) or Scarlet-V5-Dbp9Δcons (F) against the Scarlet-V5 control (n = 3 independent biological replicates). Selected pre-60S maturation factors are highlighted.

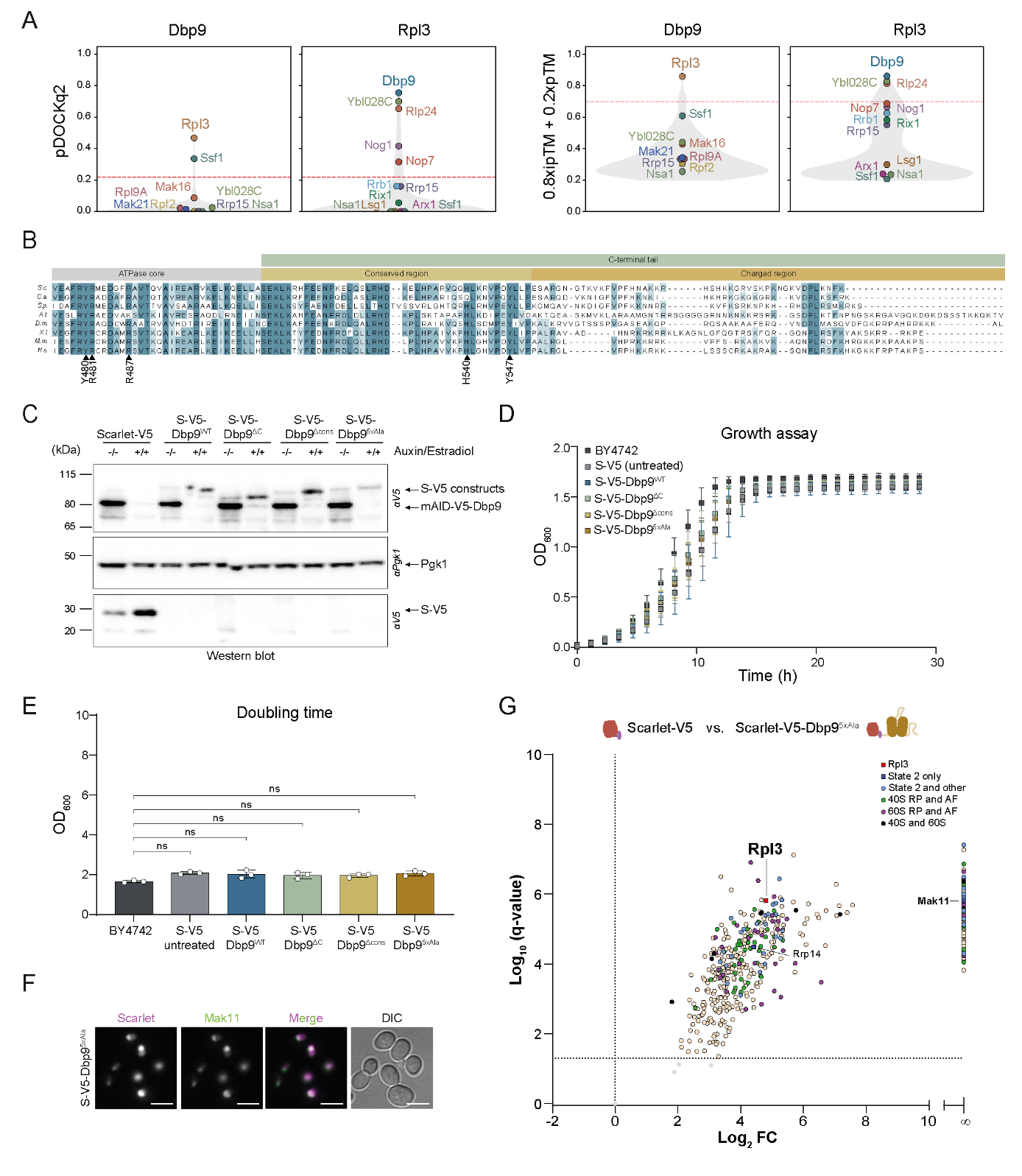

#### Figure EV6

#### Figure EV6

(A) AlphaFold-Multimer interaction screens as in Fig 6A but ranked by pDockQ2 (left panels) and 0.8 ipTM + 0.2 pTM scores (right panels). Reference thresholds of 0.23 and 0.7, respectively, are indicated. Proteins with the highest numbers of reported physical interactions in SGD are highlighted.
(B) Multiple sequence alignment of the Dbp9/DDX56 C-terminal regions from S. cerevisiae (S.c), C. albicans (C.a), S. pombe (S.p), A. thaliana (A.t), D. melanogaster (D.m), X. laevis (X.l), M. musculus (M.m) and H. sapiens (H.s), generated using MAFFT (L-INS-i). The C-terminal part of the ATPase core, and conserved and charged segments are indicated above the alignment. Blue shading indicates amino acid conservation, with darker shades representing higher conservation.
(C) Representative Western blot showing depletion of endogenous Dbp9 and expression of the Scarlet-V5 rescue constructs used in the growth assay in Fig 6C.
(D) Growth curves at 30 °C of yeast strains expressing the indicated Scarlet-V5 constructs under untreated conditions (n = 3).
(E) Corresponding doubling times calculated from D (n = 3). Statistical significance was determined by one-way ANOVA followed by Tukey's multiple-comparisons test. Bars represent mean ± SD, with individual replicates shown as dots.
(F) Representative widefield fluorescence microscopy images showing the localization of Scarlet-V5-Dbp9^5xAla^ and the nucleolar marker Mak11-mNeonGreen. Cells were imaged after 3h of induction with 100nM estradiol. Images are representative of three independent experiments. Scale bar, 5 µm.
(G) Volcano plots as in Fig 6G, comparing proteins co-immunoprecipitated with Scarlet-V5-Dbp9^5xAla^ against the Scarlet-V5 control (n = 3 independent biological replicates). Selected pre-60S maturation factors are highlighted. The control for Scarlet-V5-Dbp9^WT^ is shown in EV5E.

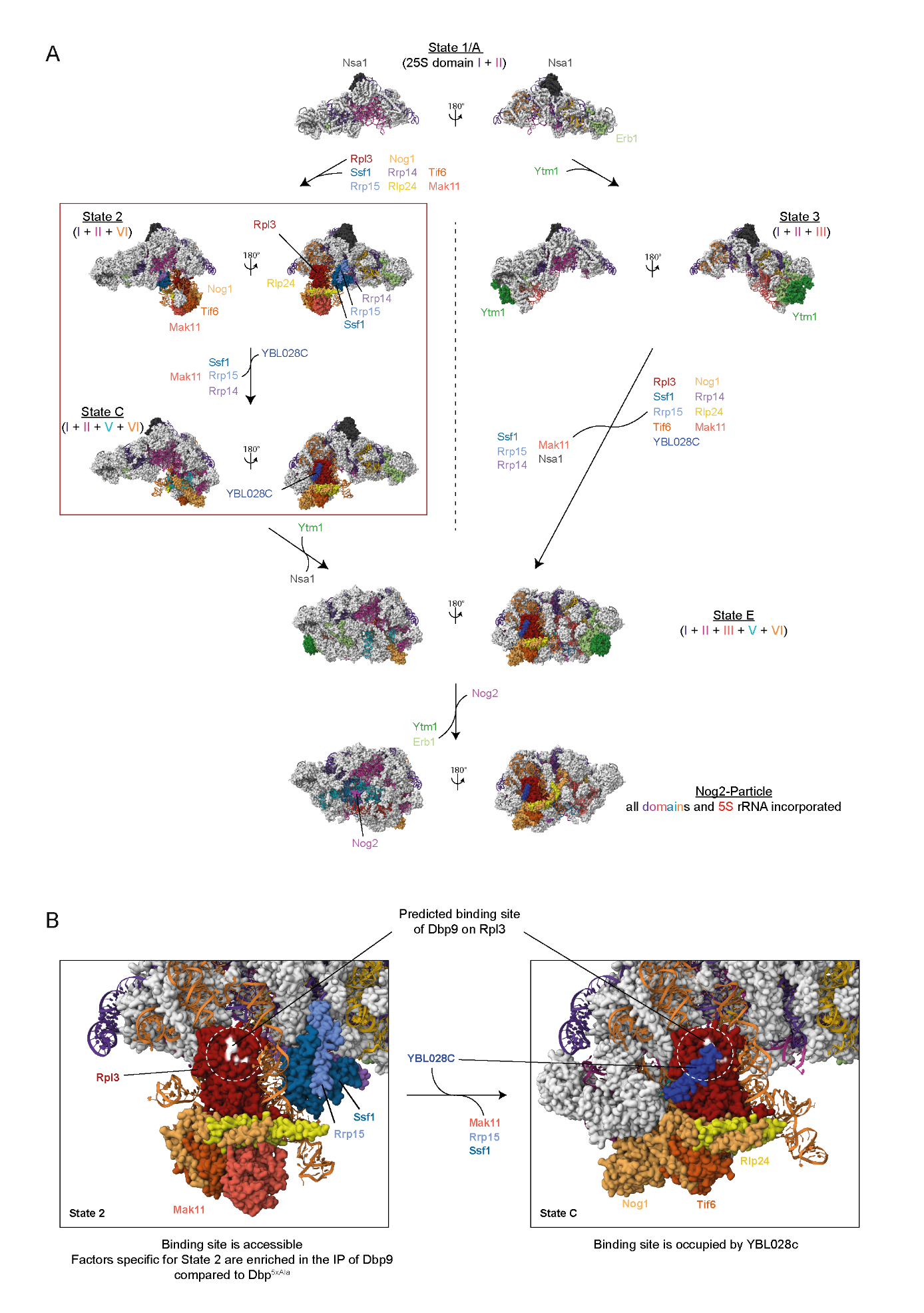

#### Figure EV7

#### Figure EV7

(A) Structural models of successive nucleolar pre-60S maturation intermediates illustrate changes in protein composition during early 60S assembly. rRNA domains are shown in cartoon representation (labeled in Roman numerals I to VI) and proteins are shown in Gaussian surface representation. Selected assembly factors and the ribosomal protein Rpl3 are highlighted as indicated, whereas the remaining proteins are shown in grey. Each intermediate is shown in two opposing views rotated by 180°. The red box highlights the transition from State 2 to State C, shown in detail in panel B. Adapted from [(Sanghai et al, 2018)](https://app.readcube.com/library/62ac40ce-43f3-4668-a40b-0ec0375cb097/all?uuid=0463332811076439&item_ids=62ac40ce-43f3-4668-a40b-0ec0375cb097:1a08c6f8-1542-4959-b149-0b19b22a5eca&ext_ids=%7B%2262ac40ce-43f3-4668-a40b-0ec0375cb097%3A1a08c6f8-1542-4959-b149-0b19b22a5eca%22%3A%7B%22pmcid%22%3A%22PMC6118127%22%2C%22pmid%22%3A%2229512650%22%2C%22doi%22%3A%2210.1038%2Fnature26156%22%7D%7D) and [(Kater et al, 2017)](https://app.readcube.com/library/62ac40ce-43f3-4668-a40b-0ec0375cb097/all?uuid=24438524237400006&item_ids=62ac40ce-43f3-4668-a40b-0ec0375cb097:8c4f60e3-9799-4cfe-a72a-b1d805fac629&ext_ids=%7B%2262ac40ce-43f3-4668-a40b-0ec0375cb097%3A8c4f60e3-9799-4cfe-a72a-b1d805fac629%22%3A%7B%22pmcid%22%3A%22PMC5745149%22%2C%22pmid%22%3A%2229245012%22%2C%22doi%22%3A%2210.1016%2Fj.cell.2017.11.039%22%7D%7D). PDB identifiers are 6EM3 (State A [(Kater et al, 2017)](https://app.readcube.com/library/62ac40ce-43f3-4668-a40b-0ec0375cb097/all?uuid=9776966294499595&item_ids=62ac40ce-43f3-4668-a40b-0ec0375cb097:8c4f60e3-9799-4cfe-a72a-b1d805fac629&ext_ids=%7B%2262ac40ce-43f3-4668-a40b-0ec0375cb097%3A8c4f60e3-9799-4cfe-a72a-b1d805fac629%22%3A%7B%22pmcid%22%3A%22PMC5745149%22%2C%22pmid%22%3A%2229245012%22%2C%22doi%22%3A%2210.1016%2Fj.cell.2017.11.039%22%7D%7D)); 6C0F (State 2 [(Sanghai et al, 2018)](https://app.readcube.com/library/62ac40ce-43f3-4668-a40b-0ec0375cb097/all?uuid=7203771776772442&item_ids=62ac40ce-43f3-4668-a40b-0ec0375cb097:1a08c6f8-1542-4959-b149-0b19b22a5eca&ext_ids=%7B%2262ac40ce-43f3-4668-a40b-0ec0375cb097%3A1a08c6f8-1542-4959-b149-0b19b22a5eca%22%3A%7B%22pmcid%22%3A%22PMC6118127%22%2C%22doi%22%3A%2210.1038%2Fnature26156%22%2C%22pmid%22%3A%2229512650%22%7D%7D)); 6EM1 (State C [(Kater et al, 2017)](https://app.readcube.com/library/62ac40ce-43f3-4668-a40b-0ec0375cb097/all?uuid=4118887146507638&item_ids=62ac40ce-43f3-4668-a40b-0ec0375cb097:8c4f60e3-9799-4cfe-a72a-b1d805fac629&ext_ids=%7B%2262ac40ce-43f3-4668-a40b-0ec0375cb097%3A8c4f60e3-9799-4cfe-a72a-b1d805fac629%22%3A%7B%22pmid%22%3A%2229245012%22%2C%22doi%22%3A%2210.1016%2Fj.cell.2017.11.039%22%2C%22pmcid%22%3A%22PMC5745149%22%7D%7D)); 6CB1 (State 3 [(Sanghai et al, 2018)](https://app.readcube.com/library/62ac40ce-43f3-4668-a40b-0ec0375cb097/all?uuid=9872341151437471&item_ids=62ac40ce-43f3-4668-a40b-0ec0375cb097:1a08c6f8-1542-4959-b149-0b19b22a5eca&ext_ids=%7B%2262ac40ce-43f3-4668-a40b-0ec0375cb097%3A1a08c6f8-1542-4959-b149-0b19b22a5eca%22%3A%7B%22doi%22%3A%2210.1038%2Fnature26156%22%2C%22pmid%22%3A%2229512650%22%2C%22pmcid%22%3A%22PMC6118127%22%7D%7D)); 6ELZ (State E [(Kater et al, 2017)](https://app.readcube.com/library/62ac40ce-43f3-4668-a40b-0ec0375cb097/all?uuid=5382023572647299&item_ids=62ac40ce-43f3-4668-a40b-0ec0375cb097:8c4f60e3-9799-4cfe-a72a-b1d805fac629&ext_ids=%7B%2262ac40ce-43f3-4668-a40b-0ec0375cb097%3A8c4f60e3-9799-4cfe-a72a-b1d805fac629%22%3A%7B%22pmid%22%3A%2229245012%22%2C%22doi%22%3A%2210.1016%2Fj.cell.2017.11.039%22%2C%22pmcid%22%3A%22PMC5745149%22%7D%7D)); 3JCT (Nog2-particle [(Wu et al, 2016)](https://app.readcube.com/library/62ac40ce-43f3-4668-a40b-0ec0375cb097/all?uuid=5540771875972442&item_ids=62ac40ce-43f3-4668-a40b-0ec0375cb097:6f71f7eb-b5ce-45ed-8045-6772caeb4e3f&ext_ids=%7B%2262ac40ce-43f3-4668-a40b-0ec0375cb097%3A6f71f7eb-b5ce-45ed-8045-6772caeb4e3f%22%3A%7B%22pmcid%22%3A%22PMC5237361%22%2C%22doi%22%3A%2210.1038%2Fnature17942%22%2C%22pmid%22%3A%2227251291%22%7D%7D)).
(B) Close-up views of the Rpl3 region in State 2 and State C. Residues of Rpl3 predicted to contribute to Dbp9 binding are highlighted in white. In State 2, the predicted interaction surface is exposed, whereas in State C it becomes occluded by YBL028C.

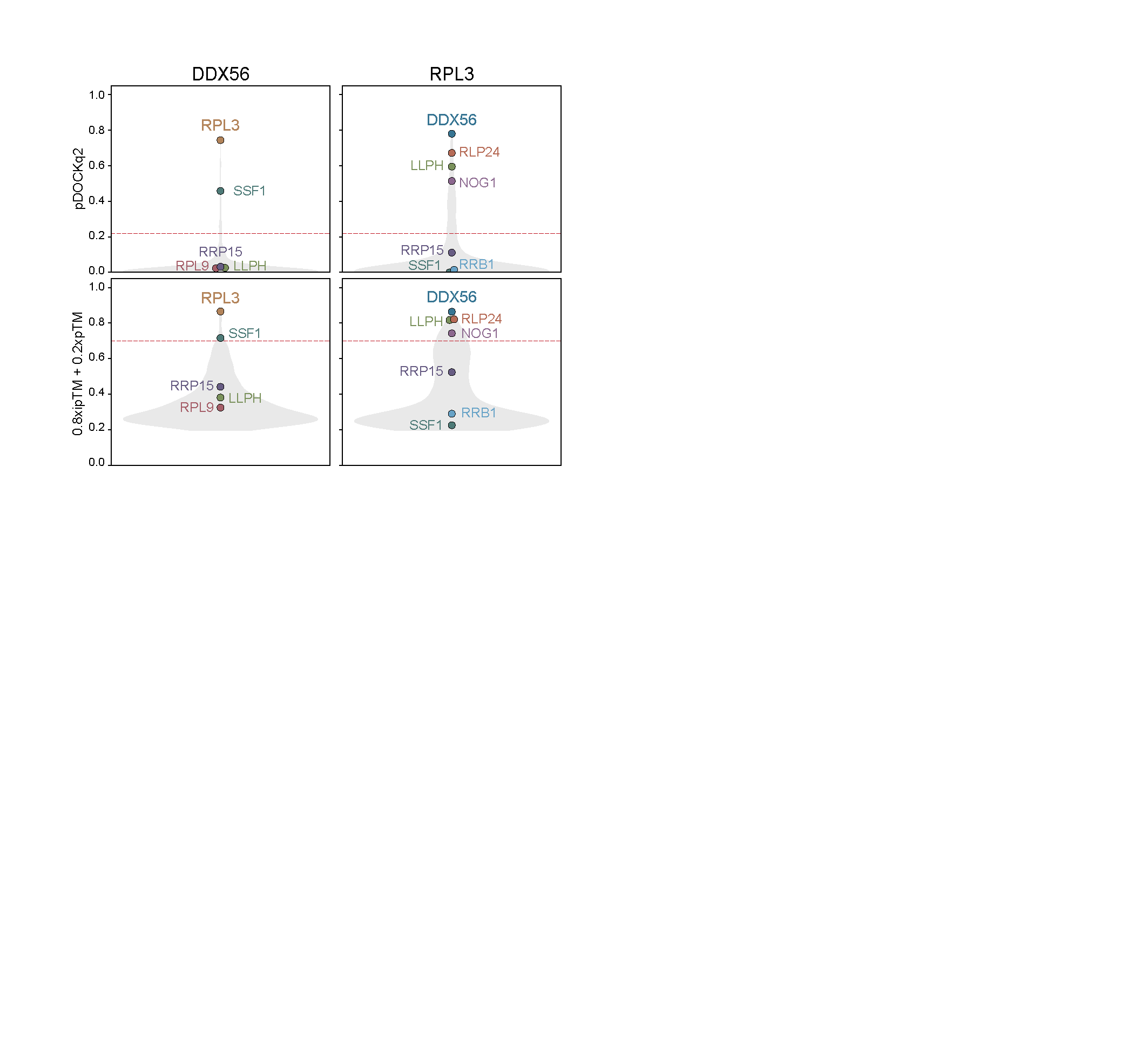

#### Figure EV8

AlphaFold-Multimer interaction screens as in Fig 8A but ranked by pDockQ2 (upper panels) and 0.8 ipTM + 0.2 pTM scores (bottom panels). Reference thresholds of 0.23 and 0.7, respectively, are indicated. Selected proteins are highlighted.
