## SupplementalTables for "The C-terminal region of Dbp9 promotes nucleolar localization and pre-60S particle engagement"

### Supplemental Tables

### Supplemental Table S1: Yeast strains used in this study

| **Name** | **Description** | **Genotype / modification relative to BY4742** | **Reference** |
| --- | --- | --- | --- |
| BY4742 | Parental strain | MATα his3Δ1 leu2Δ0 lys2Δ0 ura3Δ0 | KWY1602, Karsten Weis Lab |
| YMH574 | mAID-V5-Dbp9 | lys2Δ0::pADH-OsTIR1(F74G) MAK11::MAK11-mNeonGreen NOP56::NOP56-ymTurquoise2 DBP9::mAID-V5-DBP9 | This study |
| YMH589 | mAID-V5-Dbp9; ScarletI-V5 | his3Δ1::pTDH3-LEXA-ER-B112-CYC1term_DEG1-insluator-4xlexA-pCYC1-ymScarletI-V5-ADH1term_HIS3 lys2Δ0::pADH-OsTIR1(F74G) MAK11::MAK11-mNeonGreen NOP56::NOP56-ymTurquoise2 DBP9::mAID-V5-DBP9 | This study |
| YMH600 | mAID-V5-Dbp9; ScarletI-V5-Dbp9 | his3Δ1::pTDH3-LEXA-ER-B112-CYC1term_DEG1-insluator-4xlexA-pCYC1-ymScarletI-V5-DBP9-ADH1term _HIS3 lys2Δ0::pADH-OsTIR1(F74G) MAK11::MAK11-mNeonGreen NOP56::NOP56-ymTurquoise2 DBP9::mAID-V5-DBP9 | This study |
| YMH601 | mAID-V5-Dbp9; ScarletI-V5-Dbp9^ΔC^ | *his3Δ1::pTDH3-LEXA-ER-B112-CYC1term_DEG1-insluator-4xlexA-pCYC1-ymScarletI-V5-DBP9Δ*1*525–1782-ADH1term_HIS3 lys2Δ0::pADH-OsTIR1(F74G) MAK11::MAK11-mNeonGreen NOP56::NOP56-ymTurquoise2 DBP9::mAID-V5-DBP9* | This study |
| YMH635 | mAID-V5-Dbp9; ScarletI-V5-Dbp9^ΔN^ | his3Δ1::pTDH3-LEXA-ER-B112-CYC1term_DEG1-insluator-4xlexA -pCYC1-ymScarletI-V5-DBP9Δ1–36-ADH1term_HIS3 lys2Δ0::pADH-OsTIR1(F74G) MAK11::MAK11-mNeonGreen NOP56::NOP56-ymTurquoise2 DBP9::mAID-V5-DBP9 | This study |
| YMH590 | mAID-V5-Dbp9; ScarletI-V5-Dbp9^Δint^ | his3Δ1::pTDH3-LEXA-ER-B112-CYC1term_DEG1insluator-4xlexA-pCYC1-ymScarletI-V5-DBP9Δ994–1143-ADH1term_HIS3 lys2Δ0::pADH-OsTIR1(F74G) MAK11::MAK11-mNeonGreen NOP56::NOP56-ymTurquoise2 DBP9::mAID-V5-DBP9 | This study |
| YMH602 | mAID-V5-Dbp9; ScarletI-V5-Dbp9^DQVD^ | his3Δ1::pTDH3-LEXA-ER-B112-CYC1term_DEG1-insluator-4xlexA-pCYC1-ymScarletI-V5-DBP9-E180Q-ADH1term_HIS3 lys2Δ0::pADH-OsTIR1(F74G) MAK11::MAK11-mNeonGreen NOP56::NOP56-ymTurquoise2 DBP9::mAID-V5-DBP9 | This study |
| YMH596 | mAID-V5-Dbp9; ScarletI-V5-Dbp9^Δcons^ | his3Δ1::pTDH3-LEXA-ER-B112-CYC1term_DEG1-insluator-4xlexA-pCYC1-ymScarletI-V5-DBP9Δ1525–1650-ADH1term_HIS3 lys2Δ0::pADH-OsTIR1(F74G) MAK11::MAK11-mNeonGreen NOP56::NOP56-ymTurquoise2 DBP9::mAID-V5-DBP9 | This study |
| YMH637 | mAID-V5-Dbp9; ScarletI-V5-Dbp9^Δ++^ | his3Δ1::pTDH3-LEXA-ER-B112-CYC1term_DEG1-insluator-4xlexA-pCYC1-ymScarletI-V5-DBP9Δ1651–1782-ADH1term_HIS3 lys2Δ0::pADH-OsTIR1(F74G) MAK11::MAK11-mNeonGreen NOP56::NOP56-ymTurquoise2 DBP9::mAID-V5-DBP9 | This study |
| YMH624 | ScarletI-V5-SV40NLS | his3Δ1::pTDH3-LEXA-ER-B112-CYC1term_DEG1insluator-4xlexA-pCYC1-ymScarletI-V5-SV40NLS-ADH1term_HIS3 lys2Δ0::pADH-OsTIR1(F74G) MAK11::MAK11-mNeonGreen NOP56::NOP56-ymTurquoise2 | This study |
| YMH626 | ScarletI-V5-Dbp9 charged region | his3Δ1:: pTDH3-LEXA-ER-B112-CYC1term_DEG1-insluator-4xlexA-pCYC1-ymScarletI-V5-DBP9(1651–1782)-ADH1term_HIS3 lys2Δ0::pADH-OsTIR1(F74G) MAK11::MAK11-mNeonGreen NOP56::NOP56-ymTurquoise2 | This study |
| YMH644 | mAID-V5-Dbp9; ScarletI-V5-Dbp9^5xAla^ | his3Δ1::pTDH3-LEXA-ER-B112-CYC1term_DEG1-insluator-4xlexA-pCYC1-ymScarletI-V5-DBP9-Y480A-R481A-R487A-H540A-Y547A-ADH1term_HIS3 lys2Δ0::pADH-OsTIR1(F74G) MAK11::MAK11-mNeonGreen NOP56::NOP56-ymTurquoise2 DBP9::mAID-V5-DBP9 | This study |
| YMH627 | mAID-V5-Dbp9; ScarletI-V5-Rpl3 | his3Δ1::pTDH3-LEXA-ER-B112-CYC1term_DEG1-insluator-4xlexA-pCYC1-ymScarletI-V5-RPL3-ADH1term_HIS3 lys2Δ0::pADH-OsTIR1(F74G) MAK11::MAK11-mNeonGreen NOP56::NOP56-ymTurquoise2 DBP9::mAID-V5-DBP9 | This study |
| YMH639 | mAID-V5-Dbp9;  Rpl5-ScarletI-V5 | his3Δ1:: pTDH3-LEXA-ER-B112-CYC1term_DEG1-insluator-4xlexA -pCYC1-RPL5-ymScarletI-V5-ADH1term_HIS3  lys2Δ0::pADH-OSTIR1(F74G) MAK11::MAK11Neongreen NOP56::NOP56-ymTurquoise2 DBP9::mAID-V5-DBP9 | This study |
| YMH640 | mAID-V5-Dbp9;  Rps2-ScarletI-V5 | his3Δ1:: pTDH3-LEXA-ER-B112-CYC1term_DEG1-insluator-4xlexA -pCYC1-RPS2-ymScarletI-V5-ADH1term_HIS3  lys2Δ0::pADH-OSTIR1(F74G) MAK11::MAK11Neongreen  NOP56::NOP56-ymTurquoise2 DBP9::mAID-V5-DBP9 | This study |

### Supplemental Table S2: Plasmids used in this study

| **Name** | **Insert** | **Usage** | **Reference** |
| --- | --- | --- | --- |
| pMH1291 | HIS_10_-MBP-3C-Dbp9 | Bacterial expression | This study |
| pMH1519 | HIS_10_-MBP-3C-Dbp9^ΔN^ | Bacterial expression | This study |
| pMH1520 | HIS_10_-MBP-3C-Dbp9^Δint^ | Bacterial expression | This study |
| pMH1603 | HIS_10_-MBP-3C-Dbp9^ΔC^ | Bacterial expression | This study |
| pMH2843 | HIS_10_-MBP-3C-Dbp9^DQVD^ | Bacterial expression | This study |
| pMH2167 | HIS_10_-MBP-3C-Dbp9^Δcons^ | Bacterial expression | This study |
| pMH2841 | HIS_10_-MBP-3C-Dbp9^Δ++^ | Bacterial expression | This study |
| pMH2864 | HIS_10_-MBP-3C-Dbp9^5xAla^ | Bacterial expression | This study |
| pMH2896 | HIS_10_-MBP-3C-ScarletI-V5 | Bacterial expression | This study |
| pMH2850 | HIS_10_-MBP-3C-ScarletI-V5-[NLS-SV40] | Bacterial expression | This study |
| pMH2852 | HIS_10_-MBP-3C-ScarletI-V5-[Dbp9++] | Bacterial expression | This study |
| pMH2898 | HIS_10_-MBP-3C-ScarletI-V5-[DDX56++] | Bacterial expression | This study |
| pMH1287 | HIS_10_-TwinStrep-3C-Dbp3 | Bacterial expression | This study |
| pMH1294 | HIS_10_-MBP-3C-Fal1 | Bacterial expression | This study |
| pMH1298 | HIS_10_-MBP-3C-Has1 | Bacterial expression | This study |
| pMH1474 | HIS_10_-MBP-3C-Dbp4 | Bacterial expression | This study |
| pMH1484 | HIS_10_-MBP-3C-Spb4 | Bacterial expression | This study |
| pMH1405 | HIS_10_-MBP-3C-Dbp7 | Bacterial expression | This study |
| pMH1523 | HIS_10_-MBP-3C-Dbp2 | Bacterial expression | This study |
| pMH2501 | HIS_10_-MBP-3C-DDX56 | Bacterial expression | This study |
| pMH2897 | HIS_10_-MBP-3C-DDX56^ΔC^ | Bacterial expression | This study |
| pMH2522 | HIS_10_-MBP-3C-DDX56^ΔCcons^ | Bacterial expression | This study |
| pMH2994 | HIS_10_-MBP-3C-DDX56^Δ++^ | Bacterial expression | This study |
| pMH2614 | ScarletI-V5-Dbp9 | Yeast inducible expression | This study |
| pMH2828 | ScarletI-V5- Dbp9^ΔN^ | Yeast inducible expression | This study |
| pMH2404 | ScarletI-V5- Dbp9^Δint^ | Yeast inducible expression | This study |
| pMH2543 | ScarletI-V5- Dbp9^ΔC^ | Yeast inducible expression | This study |
| pMH2654 | ScarletI-V5- Dbp9^DQVD^ | Yeast inducible expression | This study |
| pMH2505 | ScarletI-V5- Dbp9^Δcons^ | Yeast inducible expression | This study |
| pMH2830 | ScarletI-V5- Dbp9^Δ++^ | Yeast inducible expression | This study |
| pMH2849 | ScarletI-V5- Dbp9^5xAla^ | Yeast inducible expression | This study |
| pMH2782 | ScarletI-V5-[SV40-NLS] | Yeast inducible expression | This study |
| pMH2851 | ScarletI-V5-[Dbp9++] | Yeast inducible expression | This study |
| pMH2860 | Rps2-ScarletI-V5 | Yeast inducible expression | This study |
| pMH2861 | Rpl5-ScarletI-V5 | Yeast inducible expression | This study |
| pMH1109 | - | yeast CRISPR sgRNA cloning template | pML104 [(Laughery 2015)](https://app.readcube.com/library/62ac40ce-43f3-4668-a40b-0ec0375cb097/all?uuid=15879905015495388&item_ids=62ac40ce-43f3-4668-a40b-0ec0375cb097:65ec4ddc-cd72-4bc1-9256-3a8a5b4b8536&ext_ids=%7B%2262ac40ce-43f3-4668-a40b-0ec0375cb097%3A65ec4ddc-cd72-4bc1-9256-3a8a5b4b8536%22%3A%7B%22pmid%22%3A%2226305040%22%2C%22doi%22%3A%2210.1002%2Fyea.3098%22%2C%22pmcid%22%3A%22PMC4715497%22%7D%7D) |
| pMH1369 | pADH-OsTIR1 | Generate repair template | This study |
| pMH817 | Nop56-ymTurquoise2 | Generate repair template | This study |
| pMH780 | Mak11-mNeongreen | Generate repair template | This study |
| pMH2892 | HA-Strep-Strep-DDX56 | Mammalian expression | This study |
| pMH2893 | HA-Strep-Strep-DDX56^ΔC^ | Mammalian expression | This study |
| pMH2894 | HA-Strep-Strep-DDX56^Δ++^ | Mammalian expression | This study |
| pMH2895 | HA-Strep-Strep-DDX56^Δcons^ | Mammalian expression | This study |
| pMH2917 | HA-Strep-Strep-DDX56^4xAla(YR427AA-Y486A-H491A)^ | Mammalian expression | This study |
| pMH3001 | Rpl3-V5 | Mammalian expression | This study |
| pMH2058 | HA-Strep-Strep | Mammalian expression | This study |

### Supplemental Table S3: Northern Blot probes used in this study

| **Name** | **Sequence** |
| --- | --- |
| Probe b (Aquino et al) | 5'-CGG TTT TAA TTG TCC TA-3' |
| Probe e (Aquino et al) | 5'-TGA GAA GGA AAT GAC GCT-3' |

### Supplemental Table S4: Oligonucleotides used for yeast strain generation

| **Name** | **Sequence** | **Used for** |
| --- | --- | --- |
| OL1636 | cggaaacgctatacctccacc | General sgRNA construct cloning |
| OL1637 | gcgaggaagcggaagagcg | General sgRNA construct cloning |
| OL2290 | ctagctctaaaacTTGTTACGTCTATATTCATTgatcatttatctttcactgcggagaag | sgRNA construct cloning for **OsTIR1** |
| OL2291 | AATGAATATAGACGTAACAAgttttagagctagaaatagcaagttaaaataaggctagtccg | sgRNA construct cloning for **OsTIR1** |
| OL2292 | GAAATCGAATAATCAGTTTCAATGAATATAGACGTAAgcataggccactagtggatctg | repair template cloning for **OsTIR1** |
| OL2293 | GTATGACATATGTACTTGTTTTCTTTTTTGTGCCTTTGGATATCCTTTTGTTGTTTCCGGGTG | repair template cloning for **OsTIR1** |
| OL2294 | cagatccactagtggcctatgcTTACGTCTATATTCATTGAAACTGATTATTCGATTTC | repair template cloning for **OsTIR1** |
| OL2295 | CGGGCGGTGTTGCTTTGAATC | repair template cloning for **OsTIR1** |
| OL2296 | CACCCGGAAACAACAAAAGGATATCCAAAGGCACAAAAAAGAAAACAAGTACATATGTCATAC | repair template cloning for **OsTIR1** |
| OL2297 | GAAGGGTGGCTATGTGATCCATGAC | repair template cloning for **OsTIR1** |
| OL3157 | TTGATCTTTCGTTGCAGTTTgttttagagctagaaatagcaagttaaaataaggctagtccg | sgRNA construct cloning for endogenous **mAID-V5-Dbp9** |
| OL3158 | ctagctctaaaacAAACTGCAACGAAAGATCAAgatcatttatctttcactgcggagaag | sgRNA construct cloning for endogenous **mAID-V5-Dbp9** |
| OL3151 | ACAGACTTTTTCTCATAGCTcccaccggagccaccggagccggtgctatccaggcccagc | Repair template cloning for endogenous **mAID-V5-Dbp9** |
| OL3152 | GTCAAAACTGCAACGAAAGATCAAAAAAATGAAGGAGAAGAGTGCTTGTCCTAAAGATCC | Repair template cloning for endogenous **mAID-V5-Dbp9** |
| OL3153 | CTTTGTTTGCAACAAATCCAATAATTTACCAGG | Repair template cloning for endogenous **mAID-V5-Dbp9** |
| OL3154 | ctggatagcaccggctccggtggctccggtgggAGCTATGAGAAAAAGTCTGTGGAAGGC | Repair template cloning for endogenous **mAID-V5-Dbp9** |
| OL3155 | CAAGCACTCTTCTCCTTCATTTTTTTGATCTTTCGTTGCAGTTTTGACTTAGTCTATTTC | Repair template cloning for endogenous **mAID-V5-Dbp9** |
| OL3156 | GATGAATATGCAAGTAATAAAGAGGAAACTATAACTGGAG | Repair template cloning for endogenous **mAID-V5-Dbp9** |
| OL2596 | ctagctctaaaacTTTAATCCTTACTTTTCTTCgatcatttatctttcactgcggagaag | sgRNA construct cloning for **Nop56-ymTq2** |
| OL2597 | GAAGAAAAGTAAGGATTAAAgttttagagctagaaatagcaagttaaaataaggctagtccg | sgRNA construct cloning for **Nop56-ymTq2** |
| OL2575 | gtcgacctgcagcgtacgATCCTTACTTTTCTTCTTTTTATCCTTCTTTTCCTTTTTATC | repair template cloning for **Nop56-ymTq2** |
| OL1157 | GAATTGATTGGTGAAGTGATTGGTGC | repair template cloning for **Nop56-ymTq2** |
| OL2577 | CACTACAACCACCAGAATTTATAACGGG | repair template cloning for **Nop56-ymTq2** |
| OL2576 | gctgggatcactttaggtatggatgaattgtataaaTAAAAGGAACAATGAATCGAAATAAAGTATATCCC | repair template cloning for **Nop56-ymTq2** |
| OL1034 | GGAAAAGAAAGATAAAAAGGAAAAGAAGGATAAAAAGAAGAAAAGTAAGGATcgtacgctgcaggtcgac | repair template cloning for **Nop56-ymTq2** |
| OL2578 | GGGATATACTTTATTTCGATTCATTGTTCCTTTTAtttatacaattcatccatacctaaagtgatcccagc | repair template cloning for **Nop56-ymTq2** |
| OL2579 | CTGAGCTGCACGCATGTATAgttttagagctagaaatagcaagttaaaataaggctagtccg | sgRNA construct cloning for **Mak11-mNeonGreen** |
| OL2580 | ctagctctaaaacTATACATGCGTGCAGCTCAGgatcatttatctttcactgcggagaag | sgRNA construct cloning for **Mak11-mNeonGreen** |
| OL2581 | gtcgacctgcagcgtacgTTCAAGTTCTACTGATACTTTACTCTTCTTCAATTGCTTCCG | repair template cloning for **Mak11-mNeonGreen** |
| OL1156 | CGTGGGTTTAAGGGATAGGGTGC | repair template cloning for **Mak11-mNeonGreen** |
| OL2582 | cgtcatgggtatggaTgaattgtacaagtaaGATGAATTATACATGCGTGCAGCTCAG | repair template cloning for **Mak11-mNeonGreen** |
| OL2583 | CTGGTAGGGACTCGTAGCCG | repair template cloning for **Mak11-mNeonGreen** |
| OL1036 | AAAAGAAGCGGAAGCAATTGAAGAAGAGTAAAGTATCAGTAGAACTTGAAcgtacgctgcaggtcgac | repair template cloning for **Mak11-mNeonGreen** |
| OL2584 | CTGAGCTGCACGCATGTATAATTCATCttacttgtacaattcAtccatacccatgacg | repair template cloning for **Mak11-mNeonGreen** |
